# Chd1 refines site selection by the Rap1 transcription factor through position-dependent interplay on nucleosomes

**DOI:** 10.64898/2026.12.01.770431

**Authors:** Yana Berlina, Sarah Maakouk, Enguerran Majerus, Patricia Benčić, Matteo Doudin, Maxime Mivelaz, Armelle Tollenaere, Cédric Deluz, David M. Suter, Serge Pelet, Beat Fierz

## Abstract

Transcription factors and chromatin remodelers together organize chromatin, yet how they dynamically collaborate or compete at individual nucleosomes remains largely unresolved. Here, we use single-molecule FRET and colocalization imaging to monitor real-time Chd1-mediated remodeling and binding of the pioneer factor Rap1 on the same nucleosome, varying the Rap1 motif and its position relative to the remodeling direction. At the nucleosome entry side, Rap1 forms a barrier to Chd1 remodeling, while Chd1 substantially shortens Rap1 residence time. At the exit side, Rap1 stimulates remodeling away from its motif. At internal sites, the two factors bypass each other without dissociation, and remodeling stabilizes Rap1 by increasing motif accessibility. The outcome of this bidirectional competition depends on motif strength, as weakly bound Rap1 is rapidly displaced *in vitro.* In cells, Chd1 likewise prevents an ectopic Rap1 motif from driving cryptic transcription. Remodeler competition therefore refines transcription factor site selection, maintaining transcriptional fidelity.

**Highlights:**

- Single-molecule imaging reveals real-time competition between Chd1 and Rap1
- Rap1 binding controls Chd1 remodeling, whereas Chd1 gates Rap1 binding
- At internal sites, Chd1 and Rap1 bypass each other and remodeling stabilizes Rap1
- Chd1 prevents an ectopic Rap1 motif from driving cryptic transcription

## Introduction

In eukaryotes, gene expression is regulated at the chromatin level, where nucleosome positioning, histone modifications, and the binding of sequence-specific transcription factors (TFs) together determine DNA accessibility and transcriptional output. Nucleosomes, consisting of ∼147 base pairs of DNA wrapped around a histone octamer, act as both a structural and regulatory element by restricting access to underlying DNA sequences.^1,2^ Histone-DNA interactions are not uniform along the nucleosomal DNA: they are strongest near the dyad, and progressively weaker toward the entry–exit regions, where DNA is more dynamic and transiently exposed.^3^ Accordingly, TF binding sites are frequently located at the nucleosome edge.^4^ Importantly, TFs not only bind to these accessible sites but also help define nucleosome positioning: upon their depletion, nucleosomes can reposition and occupy previously exposed binding sites, indicating that TFs act as local barriers that shape chromatin organization.^5,6^

In this context, pioneer TFs (pTFs), a class of DNA-binding proteins that can recognize and bind their target sequences within nucleosome-bound or compact chromatin, play a specifically important role, as they are instrumental in establishing DNA access and the formation of nucleosome depleted regions (NDRs).^7^ A prominent example of a pTF is the yeast protein Rap1 (Repressor/Activator Protein 1), a highly abundant and multifunctional TF that binds DNA with high affinity even in a nucleosomal context^8–10^ and can define chromatin architecture.^4,9,11,12^ As a general regulatory factor (GRF), Rap1 binds hundreds of sites within the yeast genome through its tandem Myb-type DNA-binding domain^8,13,14^ (**Figure 1A**) and contributes to the transcriptional regulation of up to ∼5% of all yeast genes.^8,15^ Moreover, beyond regulating transcription, Rap1 also plays important roles at the telomeres.^13,16–18^

**Figure 1.**
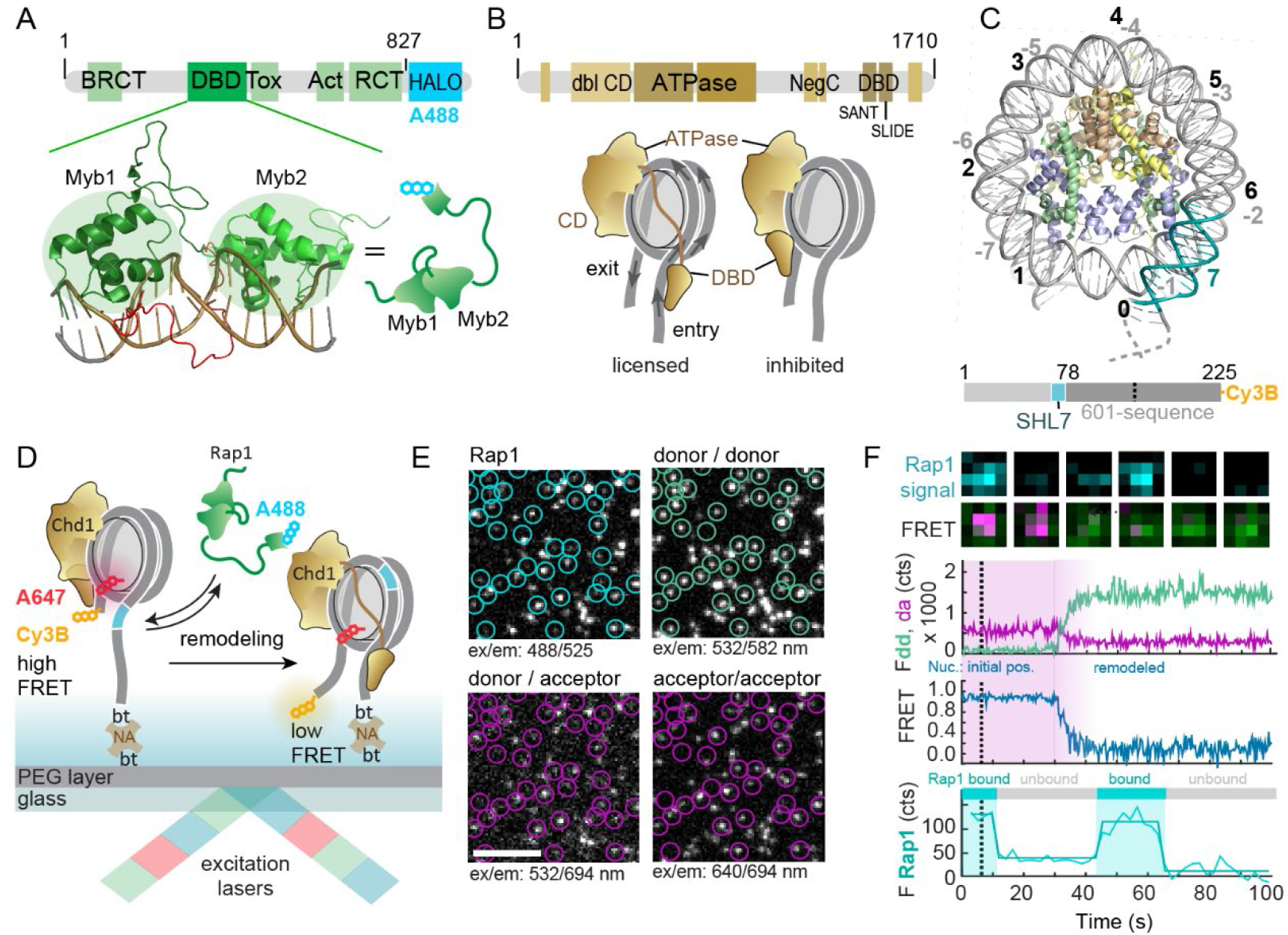
A multi-color assay to detect Chd1 chromatin remodeling modulated by Rap1. **A)** Scheme of Rap1 domain organization and DBD structure bound to DNA, showing its two Myb-type domains. PDB: 3UKG^71^. **B**) Scheme of Chd1 domain organization, showing the engagement of the ATPase motor and chromodomains (CD) at SHL2 of the nucleosome, and the DBD engaging the entry-side DNA (licensed state), or the exit DNA (inhibited state). **C**) Structure of the nucleosome indicating SHL positions. PDB: 1KX5^72^. Below, scheme of the used DNA. Blue shading: Position of engineered Rap1 binding site at SHL7. **D**) Scheme of assay for simultaneous monitoring of nucleosome remodeling and Rap1 binding by three-color single-molecule fluorescence TIRF microscopy. **E**) Microscopic images showing FRET data (Chd1 remodeling) and fluorescence emission of bound Rap1 at single nucleosomes, scale bar: 5 µm. Circles indicate detected single well-separated nucleosome positions, showing donor/acceptor emission, while avoiding signal overlap. **F**) Trace from a dynamic remodeling experiment, triggered by Chd1 influx, with simultaneous monitoring of Rap1 binding. Top: single-molecule fluorescence image for a single nucleosome position. Bottom: Donor (Fdd) and acceptor (Fda) fluorescence emission time traces, FRET efficiency time traces (shaded area indicating nucleosome position from initial to remodeled, as determined by FRET) and Rap1 fluorescence emission time traces (blue shaded area indicating when Rap1 is bound or transiently dissociated). Remodeling generally only occurs in the absence of Rap1. Dashed line: time point of Chd1 injection.

NDRs, generated through the action of pTFs, expose the underlying DNA to the transcription machinery and to additional TFs, enabling combinatorial gene regulation.^7,19–21^ Typically, NDR formation requires the activity of ATP-dependent chromatin remodelers which use the energy of ATP hydrolysis to move nucleosomes along DNA,^22–24^ thereby continuously redistributing nucleosomes across the genome.^25^ At yeast promoters, chromatin remodelers of the SWI/SNF family, principally SWI/SNF and RSC, generate NDRs by sliding and ejecting nucleosomes.^5,11,26–30^ Conversely, remodelers of the ISWI and CHD families, namely Isw1, Isw2 and Chd1, generate regularly spaced nucleosome arrays throughout the genome.^31–34^ These arrays are phased relative to reference points such as bound GRFs and the +1 nucleosome at the transcription start site (TSS).^33,35–37^ In the case of Chd1, nucleosome spacing is achieved by the remodeler sensing a sufficient length of free DNA in front of the nucleosome via its DBD. Active remodeling is licensed only when the DBD engages the entry-side DNA (**Figure 1B**); otherwise, the remodeler remains in an inhibited state.^38–48^

Ordered chromatin organization is critical for maintaining transcriptional fidelity by restricting access of the transcription machinery to inappropriate DNA regions.^49^ Yeast cells lacking Chd1 harbor chromatin defects associated with irregular nucleosome positioning.^50,51^ Consequently, disruption of nucleosome positioning exposes normally occluded promoter-like sequences, leading to binding of TFs to inaccessible sites, transcription initiation from non-canonical sites and the production of aberrant transcripts, a phenomenon known as cryptic transcription.^52–54^

At promoters, where NDRs are formed, and across gene bodies, where cryptic transcription is repressed, chromatin remodelers and TFs act in concert, either cooperatively or competitively: remodelers can restrict TF binding by positioning nucleosomes over target motifs,^55,56^ whereas TFs can recruit remodelers to specific genomic regions and act as barriers that constrain their activity.^20,57–59^ Indeed, previous bulk or end-point experiments showed that TFs can modulate chromatin remodeling depending on their position relative to nucleosomes^40,60–64^, with ISWI-type remodelers mostly constrained by TFs, whereas SWI/SNF-type remodelers efficiently evict bound factors;^65^ in other cases, TFs bias remodeling direction.^10,66^

Here, we focus on the competition between Rap1 and Chd1 as a model for this interplay. Rap1, as a GRF and pTF, has evolved to invade chromatin at target regulatory sites, whereas Chd1 organizes nucleosome arrays and phasing, thereby preventing TF binding at ectopic sites within gene bodies. Using a fully defined reconstituted system, we ask how Rap1 directs Chd1 remodeling, how Chd1 conversely determines Rap1 access, and how the interplay of these two factors generates a defined chromatin regulatory landscape.

Previous work could not resolve how such interactions unfold at individual nucleosomes in real time. To address this, we combine single-molecule Förster resonance energy transfer (smFRET) to monitor nucleosome remodeling with fluorescence colocalization microscopy to simultaneously observe TF binding dynamics. Our findings reveal a bidirectional, position- and affinity-dependent competition for nucleosomal DNA between a pTF and a remodeler. These observations offer a mechanistic framework for how pTFs locally modulate chromatin, whereas remodelers refine TF target-site selectivity, sharpening their binding profile and suppressing ectopic binding and cryptic transcription initiation.

## Results

### A single-molecule assay to monitor the dynamic interplay between Rap1 and Chd1

To investigate how Rap1 affects Chd1 remodeling efficiency, we first focused on Rap1 bound at the edge of the nucleosome on the DNA entry side, at superhelical location 7 (SHL7; **Figure 1C**). This is a relevant configuration, as binding motifs for Rap1 and other transcription factors are frequently positioned near nucleosome entry-exit regions.^4^ Conversely, productive Chd1 remodeling requires engagement with extranucleosomal entry DNA^43^, and blockage at these sites has been shown to modulate remodeling efficiency in bulk assays.^40^

To monitor Chd1-catalyzed nucleosome remodeling in real time and to directly observe any effects the presence of Rap1 may have on remodeler activity, we implemented a smFRET nucleosome remodeling assay.^67,68^ We assembled mononucleosomes using recombinant histone octamers carrying a FRET acceptor fluorophore (Alexa Fluor 647, A647) on H2A (**Supplementary Fig. 1A-S**) on a 225-bp DNA fragment labeled with Cy3B as FRET donor. The DNA carried a Widom 601 positioning sequence^69^ near one end, leaving a 78-bp extranucleosomal linker on one side and no linker DNA on the other. Because Chd1 requires linker DNA to engage the nucleosome, this design restricts sliding to a single direction, toward the linker arm. In the initial edge-positioned state, the donor fluorophore on DNA is located close to the acceptor on the histone octamer, resulting in high FRET efficiency, whereas remodeling increases the inter-dye distance resulting in a decrease in FRET efficiency. For these experiments, the DNA additionally contained a Rap1 binding site positioned at SHL7 relative to the 601 dyad (**Figure 1C-D** and **Supplementary Table 1**). We further recombinantly expressed and purified Chd1 remodeler from insect cells and validated its activity in shifting nucleosomes (**Supplementary Fig. 2A-D**). Finally, we expressed and purified Rap1 as a Halo-tag fusion from insect cells, labeled it with Alexa Fluor 488 (AF488) dye, and validated its DNA binding ability via electromobility shift assays (EMSA) (**Supplementary Fig. 2E-I**).

We then immobilized the fluorescently labeled nucleosomes via the biotinylated linker arm in PEG-passivated flow chambers. Injecting Rap1 allowed us to observe its binding interaction with the immobilized nucleosomes via single-molecule total internal reflection fluorescence (smTIRF) microscopy in the blue/green channel (**Figure 1D-E**). Adding Chd1 and ATP initiated remodeling, with the nucleosome sliding away from the DNA end towards the biotin-carrying DNA arm (**Figure 1D-F**). Remodeling was monitored by changes in FRET efficiency, from a high- to low-FRET state, calculated from donor and acceptor emission in the orange/red and far-red channels, respectively. Employing an alternating laser excitation (ALEX) approach^70^ enabled us to observe Rap1 binding and nucleosome remodeling processes simultaneously (**Figure 1D-E**). Time traces for individual nucleosomes were then analyzed, correlating Rap1 binding events and nucleosome remodeling (**Figure 1F**). Remodeling proceeded almost immediately after Chd1 injection in the absence of Rap1 (**Supplementary Fig. 3A-B**). In contrast, we frequently observed that FRET remained high while Rap1 was bound, and that the onset of remodeling followed Rap1 dissociation (**Figure 1F**). In other molecules, no remodeling occurred during the observation window (**Supplementary Fig. 3E**). This suggested that Rap1 bound at the entry site delays or prevents Chd1-mediated sliding.

### Nucleosome edge-positioned Rap1 controls Chd1 remodeling

Having established a multi-color single-molecule assay, we set out to systematically explore how Rap1, bound at different positions on the nucleosome, may influence nucleosome remodeling. As a reference, we first characterized Chd1 activity on nucleosomes assembled on DNA lacking a Rap1 binding site (**Figure 2A**, **Supplementary Fig. 1S** and **Supplementary Table 1**). In each experiment, 0.5 nM Rap1 was injected and pre-bound. Then we washed out unbound protein before introducing 20 nM Chd1, a concentration close to its reported Kd towards nucleosomes^31^. In the absence of a specific binding site, Rap1 was not stably retained on nucleosomes (**Supplementary Fig. 3C-D**), and we therefore did not expect an effect on remodeling dynamics. A two-dimensional histogram of FRET efficiency over time for the nucleosome population of one measurement (∼250 molecules) showed a rapid decrease in FRET after Chd1 injection, reflecting nucleosome remodeling. A rastergram of the corresponding single-nucleosome FRET traces (each row representing a single nucleosome, with FRET efficiency color-coded over time and traces sorted by the onset of remodeling) further confirmed efficient remodeling across the whole population, indicating that Rap1 does not affect Chd1 activity in the absence of a specific binding site (**Figure 2B**). To quantitatively compare remodeling kinetics between samples, we determined “survival times” of unremodeled nucleosomes, defined as the time between Chd1 injection and the first decrease in FRET efficiency, which marks the onset of remodeling (**Figure 2C**). Plotting these as cumulative histograms allowed us to extract a characteristic survival time constant (τ) from a single-exponential fit (**Figure 2D**, and **Supplementary Table 2**).

**Figure 2.**
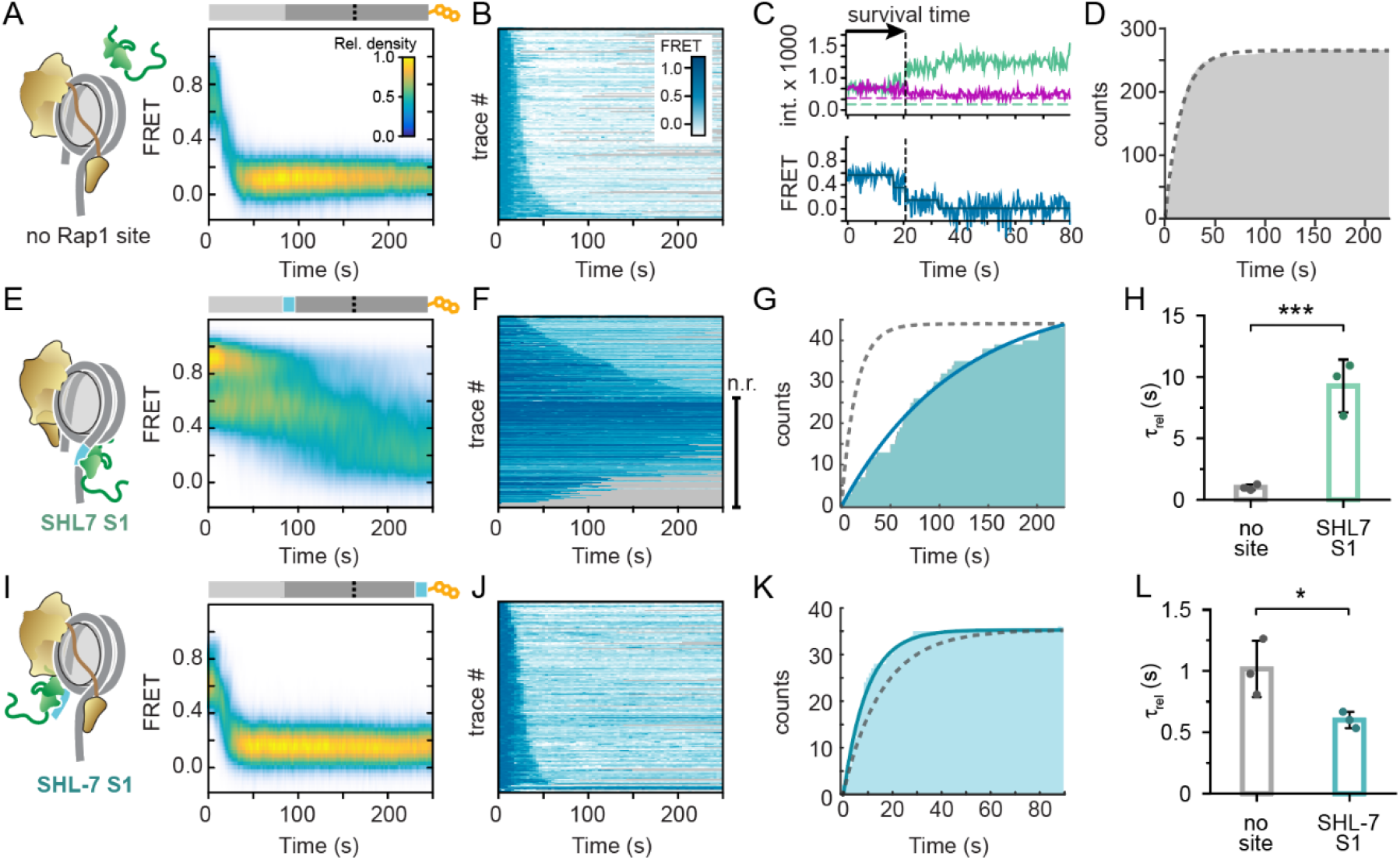
TF position-dependent blockage or stimulation of Chd1 chromatin remodeling. Chd1 remodeling of nucleosomes without a Rap1 site (no site; **A**–**D**) or with Rap1 site S1 at SHL7 (SHL7 S1; **E**–**H**) or SHL-7 (SHL-7 S1; **I**–**L**), in the presence of 0.5 nM Rap1. Bars above the histograms show the DNA construct with the Rap1 site (cyan), the dyad (dotted line) and the biotin anchor (orange). **A, E, I**) 2D histograms of FRET efficiency after Chd1 injection, pooled from n = 3 independent experiments. Trace numbers are given in **Supplementary Table 2**. **B, F, J**) Rastergrams of the data in A, E and I. Each row represents one nucleosome, with FRET efficiency color-coded over time and traces sorted by the time at which FRET drops below 0.3; grey, after trace end; n.r., not remodeled. (**C**) Example trace illustrating how the survival time of unremodeled nucleosomes is determined: the time until the first FRET decrease (dashed line). **D, G, K**) Cumulative histograms of survival times from one representative experiment, fitted with a single exponential function (solid line); the dashed grey line shows the no-site fit for comparison (Remaining repeats are shown in **Supplementary** Fig. 3). **H, L**) Relative survival times (τ_rel_) for indicated nucleosomes. Bars show mean ± SD of n = 3 independent experiments (dots); two-tailed Student’s t-test; *P < 0.05, ***P < 0.001. Fit values and statistics are given in **Supplementary Table 2**.

For nucleosomes lacking a Rap1 binding site, the average survival of the non-remodeled population was found to be τ = 15.2 ± 2.4 s (**Figure 2D**). Because Chd1 remodeling efficiency varied slightly between experiments performed on different days with different Chd1 and buffer aliquots (τ ranging from 13.8 - 19.7 s, **Supplementary Table 2**), we measured Chd1 activity in the absence of Rap1 alongside every experiment. We then normalized each survival time measured with Rap1 to the matching Rap1-free reference (**Methods**). For nucleosomes without a Rap1 binding site, τ was found to be very similar with or without Rap1 present (τ_rel_ = 1.0 ± 0.2).

We then introduced a strong Rap1 binding site, S1 (**Supplementary Table 1**), from the RPL30 promoter,^10^ at the nucleosomal DNA entry site at SHL7 (SHL S1, **Figure 1C**). Rap1 bound more stably to these nucleosomes (**Supplementary Fig. 3E-F**), and only nucleosomes showing Rap1-specific fluorescence were included in the subsequent analysis. Bound Rap1 strongly impaired remodeling, as reflected by a much slower FRET decrease (**Figure 2E**) and the detection of a substantial fraction of nucleosomes that were never remodeled (**Figure 2F**). Of note, throughout these reactions, we observed two FRET populations. To effects contribute to their appearance: First, nucleosomes may carry an acceptor dye on both copies of H2A or either on the proximal or the distal H2A, and distal-only acceptor species will result in a mid-FRET population^73^. Second, Chd1 binding before the onset of active remodeling induces dynamic unwrapping of the exit DNA, which transiently lowers FRET.^44,74,75^ Analyzing the survival times of the non-remodeled population (**Figure 2G**) revealed a ∼10-fold increase in the remodeling time compared to nucleosomes lacking a Rap1 binding site (τ_rel_ = 9.3 ± 2.2, **Figure 2H** and **Supplementary Table 2**). Thus, pre-bound Rap1 can effectively block nucleosome remodeling towards its binding site.

Next, we moved the site S1 to the DNA exit site close to SHL-7 (SHL-7 S1; **Figure 1C**, **Supplementary Table 1**). Here, bound Rap1 stimulated remodeling: the entire population was remodeled, and onset of remodeling was faster than for nucleosomes without a Rap1 site (**Figure 2I, J**, and **Supplementary Fig. 3G-H**). Survival analysis (**Figure 2K**) revealed a 1.7-fold decrease in remodeling delay after Chd1 injection, compared to nucleosomes lacking a Rap1 binding site (τ_rel_ = 0.6 ± 0.1, **Figure 2L** and **Supplementary Table 2**).

Together, these results reveal that Rap1 regulates Chd1 remodeling in a position-dependent manner. When bound at the DNA entry site, Rap1 acts as a barrier that strongly impedes remodeling, whereas at the exit site it does not hinder but rather stimulates Chd1 activity, suggesting that Rap1 can impose directionality on Chd1-mediated nucleosome sliding. Our findings are consistent with the model that the Chd1 DNA binding domain has to engage DNA at the nucleosome entry side to license remodeling by Chd1.^39,40,42,43,47^ At the entry side, the DBD competes with pre-bound Rap1 for DNA access, delaying or preventing licensing. Conversely, Rap1 bound at the exit site occupies DNA that would otherwise be available to the DBD, shifting the balance of DBD binding towards the entry side and thereby increasing the likelihood that Chd1 adopts a remodeling-competent configuration.

### Rap1 is displaced by Chd1 at the nucleosome entry site

We then wondered how Rap1 residence times at the nucleosome entry sites are affected by Chd1-dependent nucleosome remodeling. We thus first determined Rap1 residence times on nucleosomes in the absence of Chd1, using single-molecule colocalization microscopy. As previously established^10^, we injected fluorescently labeled Rap1 into flow-cells containing immobilized nucleosomes and detected its nucleosome association by the colocalization of Rap1 single-molecule detections with nucleosome positions, over 1800 s. Of note, for experiments solely designed to observe binding dynamics and not requiring a FRET readout, we changed the labeling scheme to Rap1 labeled with JF549, and nucleosomes labeled with A647 (**Figure 3A**). smTIRF analysis of Rap1 binding reactions to nucleosomes with S1 at SHL7 (**Figure 3A**) yielded time traces of binding events for individual nucleosomes (**Figure 3B** and **Supplementary Fig. 4C** for more traces). Of note, a single Rap1 motif has the ability to accommodate two Rap1 molecules, albeit at lower affinity,^14^ and additional molecules may bind nonspecifically, resulting in higher fluorescence emission levels visible in the traces. At the Rap1 concentrations used, most binding events however corresponded to single Rap1 molecules. From extracted time traces, we determined the length of bright binding events (t_bound_) and of dark states between binding events (t_unbound_). We then constructed cumulative lifetime histograms for Rap1 nucleosome dissociation kinetics using the obtained length of individual binding events (**Figure 3C** and **Supplementary Fig. 4D**). A dual exponential fit to the obtained histogram revealed two time constants, with the longer one attributed to the specific residence time at the S1 site (τ_off,s_ = 493 ± 30 s)^10^. In contrast, in the absence of a binding site, no such long binding events were observed, while shorter binding events, corresponding to non-specific DNA and nucleosome interactions persisted (**Figure 3D**). Moreover, the Rap1 residence times at SHL-7 for S1 were not substantially different (τ_off,s_ = 562 ± 107 s, **Figure 3E**).

**Figure 3:**
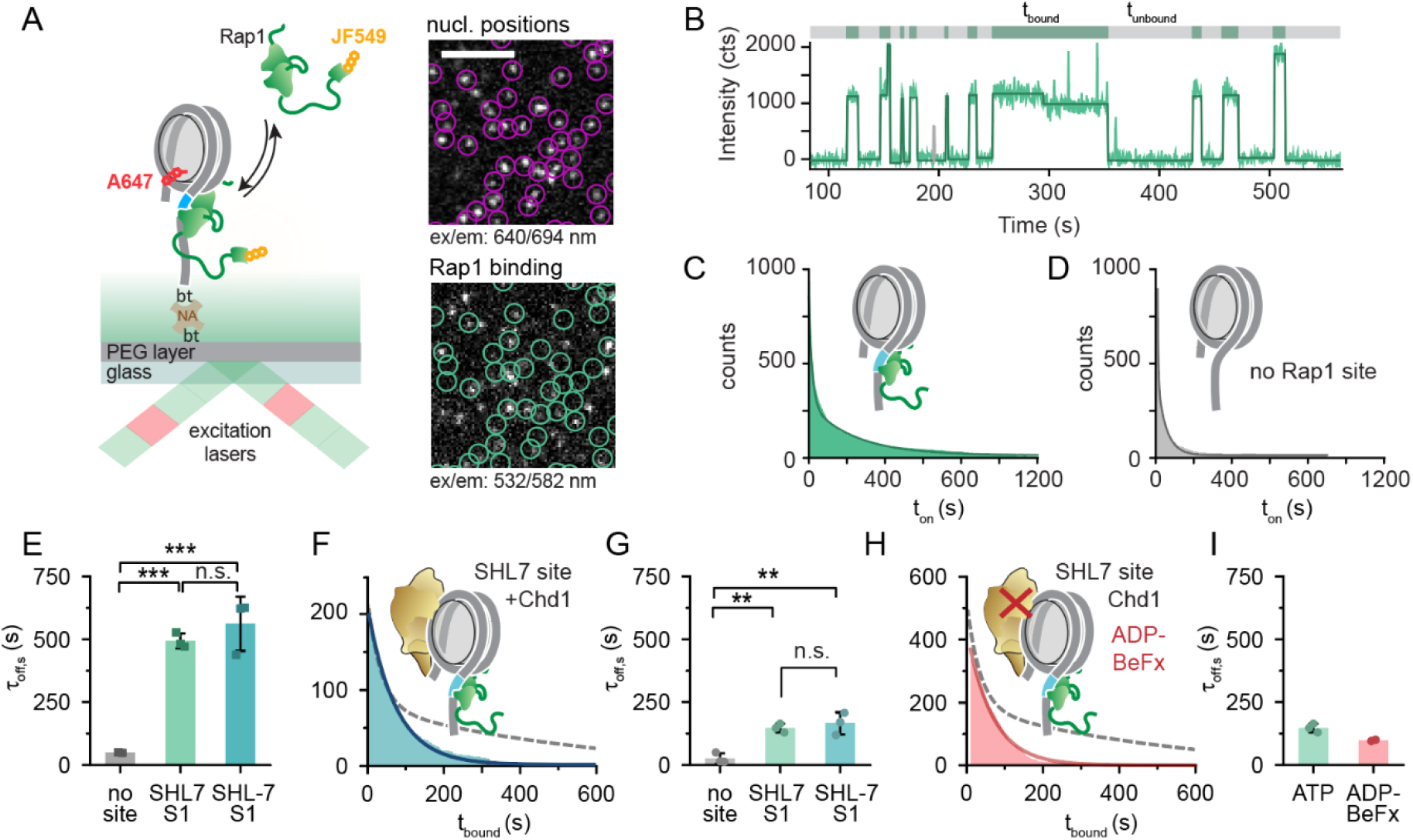
Rap1 dissociation is accelerated by Chd1. **A**) Scheme of Rap1 nucleosome binding experiment. Right: Single movie frames from Rap1 nucleosome binding experiment to site S1 at SHL7. Top: nucleosome channel; bottom: Rap1 channel **B**) Binding trace for Rap1 to nucleosomes containing the S1 site at SHL7. t_bound_, time intervals for bound Rap1; t_unbound_, search time intervals between binding events. (**C-D**) Binding kinetics: cumulative histogram of t_bound_ times for site S1 at SHL7 (**C**) and without Rap1 binding sites (**D**). Fit: dual exponential decay to obtain residence times. The longer residence time is attributed to specific binding (τ_off,s_). **E**) Bleaching-corrected residence times (τ_off,s_, see **Methods**) for Rap1 binding to indicated nucleosomes. **F**) Cumulative histogram of t_on_ times for S1 at SHL7 during active remodeling. Fit: single-exponential decay. Dashed line: Rap1 binding in the absence of Chd1 (panel C). **G**) Bleaching-corrected residence times for Rap1 binding to indicated nucleosomes during remodeling. **H**) Cumulative histogram for Rap1 binding in the presence of inactive Chd1, bound by ADP-BeFx. Fit: single exponential decay. Dashed line: Rap1 binding in the absence of Chd1 (panel C). **I**) Bleaching-corrected residence times for Rap1 binding S1 at SHL7 with active or inactive remodeling. For further repeats for all panels, see **Supplementary** Fig. 4**-5**, for full fit parameters see **Supplementary Table 3-4.** n = 3 for all experiments besides ADP-BeFx (n=2). Error bars are SD; statistical testing: one-way ANOVA with Tukey’s multiple comparison test. *P < 0.05, **P < 0.01, and ***P < 0.001; ns, not significant.

We next compared these binding kinetics with Rap1 residence times in the presence of Chd1 (**Figure 3F, G**), measured from the Rap1 fluorescence signal in our single-molecule remodeling experiments (**Figure 1F**). At both SHL7 and SHL-7, Rap1 bound to S1 dissociated much more rapidly when Chd1 was bound to nucleosomes (τ_off,s_ = 147 ± 17 s for SHL7 and 166 ± 44 s for SHL-7), than in its absence (see above). Note, that in the presence of Chd1, Rap1 labeled with A488 was imaged at 4.2 s per frame to extend the imaging window due to photobleaching (**Methods**). This precludes detection of the short, nonspecific binding events resolved for Rap1 labeled with JF549 at 500 ms per frame, and resulted in apparent single-exponential decays (**Figure 1F**). Notably, the observed acceleration of Rap1 dissociation did not require ATP hydrolysis or nucleosome sliding, as replacing ATP with the non-hydrolyzable ATP analog ADP·BeFx shortened Rap1 residence times to a comparable extent (**Figure 3H, I**). In contrast, the effect of Chd1 on Rap1 was attenuated with AMP-PNP (**Supplementary Fig. 5G**), in agreement with the substantially less stable Chd1-nucleosome complexes formed with AMP-PNP than with ADP·BeFx.^76^ Together, these data reveal a reciprocal competition between Rap1 and Chd1 for nucleosome-flanking DNA. Bound Rap1 impedes remodeling when positioned at the entry side (SHL7) but stimulates it at the exit side (SHL-7), whereas Chd1 binding accelerates Rap1 dissociation at both positions, independently of nucleosome sliding.

### Chd1 can bypass Rap1 bound at internal nucleosome sites

In yeast, Rap1 target promoters become occupied by nucleosomes after depletion of the TF, as its pioneer activity is required to keep these sites open. Conversely, re-expression of Rap1 rapidly restores NDRs at its targets.^10,12,39,77^ To fulfill this function, Rap1 must first engage its binding sites within nucleosomal DNA and occupy the site while chromatin remodelers reposition or evict the nucleosome to establish an NDR. We therefore asked how Rap1 interacts with nucleosomes that are actively being remodeled by Chd1. We installed site S1 at SHL2 and performed single-molecule remodeling experiments in the presence of Rap1 (**Figure 4A**). We were surprised to observe that Rap1 binding was long-lived and persisted throughout nucleosome remodeling (**Figure 4B**). Conversely, nucleosome remodeling, as indicated by loss of FRET efficiency after Chd1 injection (**Figure 4C**), was proceeding unhindered for the majority of nucleosomes (**Figure 4D**). When analyzing the remodeling kinetics of nucleosomes with S1 at SHL2 in the presence of Rap1 (**Figure 4E**) we could not detect any delaying effect of Rap1 compared to nucleosomes in the absence of any TF (**Figure 4F**). To test if this lack of any blocking activity by Rap1 was due to the position of the S1 site within the nucleosome, we repeated the analysis, this time placing S1 at the opposite side of the nucleosome at SHL-2 (**Figure 1C**). Similarly, no delaying effect of Rap1 binding on Chd1 driven remodeling was detected (**Supplementary Fig. 3K-L** and **Supplementary Table 2**). Together, these data show that Rap1 can stay associated to the nucleosome during remodeling without affecting Chd1 activity, and only Rap1 positioned at the DNA entry site impairs remodeling.

**Figure 4:**
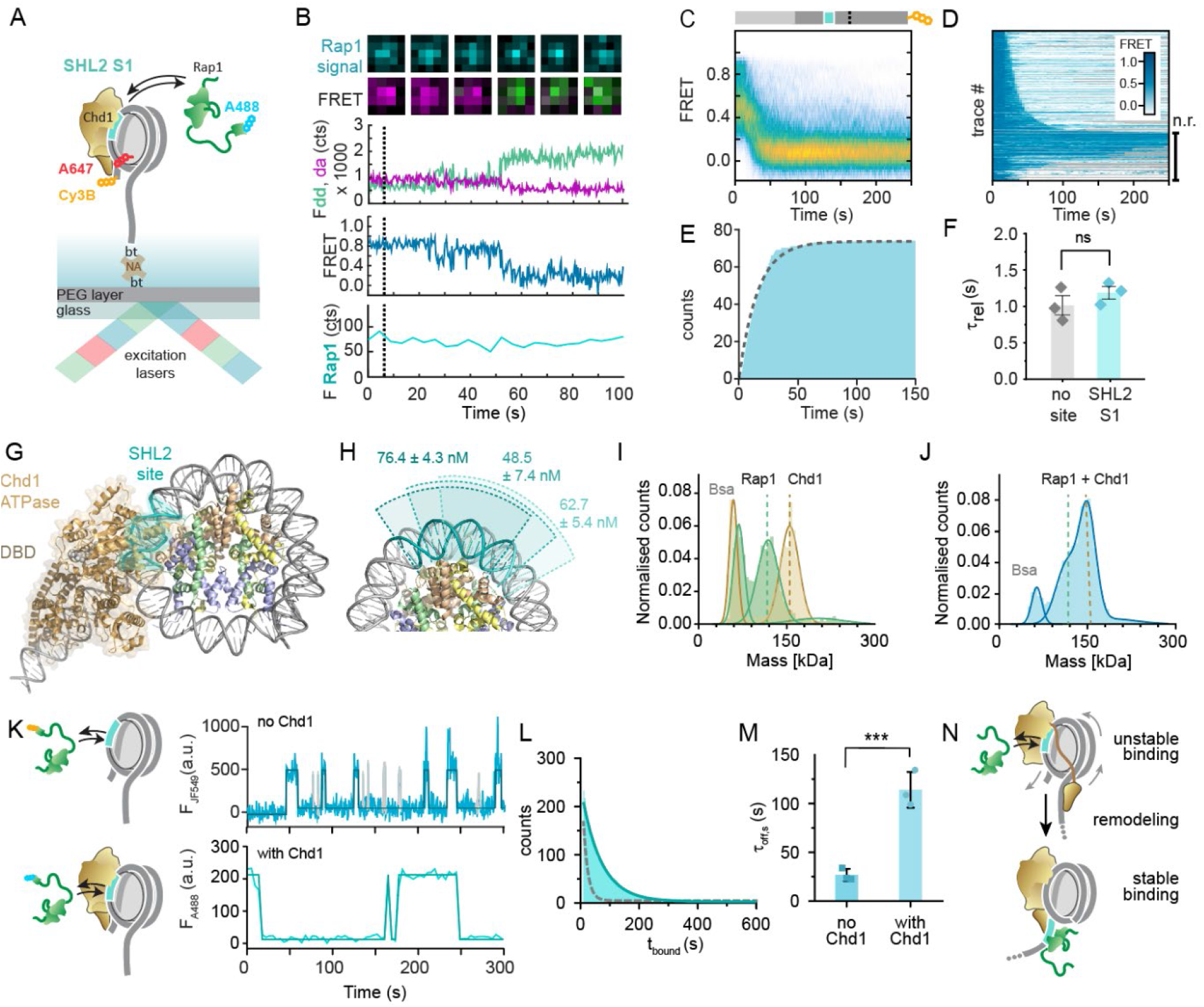
Single-molecule observation of Chd1-Rap1 bypass at internal nucleosome sites. **A)** Scheme of assay for monitoring nucleosome remodeling and Rap1 binding at internal nucleosome positions (S1 at SHL2). **B**) Trace from a dynamic remodeling experiment with Rap1 binding at SHL2. Top: single-molecule fluorescence image for a single nucleosome position. Bottom: Donor (Fdd) and acceptor (Fda) fluorescence emission time traces, FRET efficiency time traces and Rap1 fluorescence emission time traces. Dashed line: time point of Chd1 injection. **C**) 2D FRET efficiency histogram upon Chd1 injection for nucleosomes with S1 at SHL2, in the presence of 0.5 nM Rap1. Data accumulated from n=3 independent experiments. **D**) Rastergram of the data in C). **E**) Cumulative histogram of survival times of SHL2 S1 nucleosomes, in the presence of Rap1. Data from an individual experimental repeat (for remaining repeats, see **Supplemental Fig. 3I-J**). **F**) Comparison between remodeling delay of nucleosomes lacking a Rap1 binding site (no site) and with S1 at SHL2. **G**) Structural model showing the relative position of S1 at SHL2 on a nucleosome bound by Chd1 (PDB code: 5O9G^48^). **H**) Affinities of Rap1 to S1 positioned in different registers on the nucleosome surface, adapted from ref. ^10^ **I**) Mass photometry analysis of Rap1 and Chd1 individually. BSA was added to reduce surface attachment. **J**) Mass photometry analysis of a combined sample of Rap1 and Chd1. **K**) Single-molecule traces of Rap1 binding dynamics in the absence (top) or presence (bottom) of Chd1. See **Supplemental Fig. 4-5** for further trace examples. **L**) Binding kinetics: cumulative histogram of t_on_ times for site S1 at SHL2 in the presence (blue, fit: single-exponential decay) or absence (grey, fit: dual-exponential decay) of Chd1. See **Supplementary** Fig. 4**-5** for further repeats and **Supplementary Table 3-4** for fit parameters. **M**) Comparison of Rap1 residence times in the presence or absence of remodeling. n = 3, error bars are SD; statistical testing: two-tailed Student’s t-test. ***P < 0.001. **N**) Rap1’s residence time increases as nucleosomal DNA becomes available during remodeling. **F, M**) n = 3 for all experiments. Error bars are SD; statistical testing: Student’s t-test. ***P < 0.001; ns, nonsignificant.

When the S1 site at SHL2 is mapped onto available Chd1:nucleosome structures,^43,44,47,48,78,79^ Chd1 appears to occlude a large part of the Rap1 binding site (**Figure 4G**). However, the Rap1 DBD contains two Myb domains that can bind DNA independently engaging half-motifs (**Figure 1A**), which allows Rap1 to engage partially occluded sites efficiently. In a previous study,^10^ we shifted the S1 site along the nucleosome surface in 3-bp steps, so that a different part of the motif was occluded by histone-DNA contacts at each position (**Figure 4H**). Remarkably, when determining Rap1 affinity to those sites using electrophoretic mobility shift assays (EMSA), we found that it bound all positions with similar affinity (summarized in **Figure 4H**).^10^ This indicates that Rap1 can accommodate differentially occluded motifs. We thus hypothesize that Rap1’s ability to engage DNA in such a flexible manner, together with its ability to bind DNA nonspecifically and transiently, may allow it to remain associated with the nucleosome during remodeling and enable passage of the Chd1 ATPase motor.

Still we wanted to investigate if Rap1 may bind Chd1 specifically, providing an alternative retention mechanism. First, we screened tiled Rap1 fragments for direct Chd1 interactions using AlphaFold3^80^ (**Supplementary Fig. 5L**). This analysis did not reveal any potential interaction segments. Next, we probed direct interactions of Chd1 and Rap1 experimentally, using mass photometry.^81^ Analyzed separately, both proteins were detected according to their molecular masses (**Figure 4I**), and when combined the resulting mass histograms did not show any complex, but solely the superposition of the two monomeric proteins (**Figure 4J**), indicating that Rap1 does not form any high-affinity complex with Chd1, and that bypass is mediated by DNA engagement of the Rap1 DBD.

Having established that Rap1 does not inhibit or delay remodeling at SHL2 or SHL-2, we analyzed the effect of Chd1 on its residence time. In the absence of Chd1, Rap1 only bound transiently to its motif displayed on the nucleosome surface, due to the partial occlusion of the target site (**Figure 4K**), and we observed an average residence time of τ_off,s_ = 26.7 ± 6.2 s (**Figure 4L,M**). In contrast, in the presence of Chd1, the Rap1 residence times were substantially prolonged (τ_off,s_ = 114 ± 18 s, **Figures 4K-M**). Together, this indicates that Rap1 binding is stabilized by remodeling of the nucleosome: in the initial state the binding site resides on the nucleosome surface, being partially occluded by histones, resulting in transient Rap1 binding. Upon remodeling, the site including the bound TF is pushed to the periphery or even completely out of the nucleosome, allowing more stable Rap1 association (**Figure 4N**), subsequently preventing the nucleosome from moving back onto its position.

### Rap1’s ability to control remodeling depends on the binding motif strength

Rap1 can only delay or block remodeling if it binds stably enough to keep the Chd1 DBD from engaging entry-side DNA and thereby licensing nucleosome sliding. We therefore asked whether there is a threshold of binding stability below which Rap1 no longer impairs Chd1 activity. To test this, we generated a series of DNA constructs containing Rap1 motifs of decreasing affinity. Strong Rap1 motifs are split into two half sites and come in two flavors: promoter-type or telomere-type^82–84^ (**Figure 5A**), ranging from pM to nM affinity.^10,14,85,86^ The stronger Rap1 binding site in the RPL30 promoter, S1, resembles telomere-type sites, whereas a second Rap1 site, S2, has more in common with promoter-type motifs (**Figure 5B**), and is markedly weaker with a *K_D_* about 2-3 times higher (28 nM vs 11 nM for S1, as determined by electromobility shift assay, EMSA).^10^ In addition to those two naturally occurring motifs, we further generated two additional variants of S1, where we mutated either the second half site (S1*), or introduced a mismatch into the first half site (S1**, **Figure 5B**), with the goal of progressively weakening site strength.

**Figure 5:**
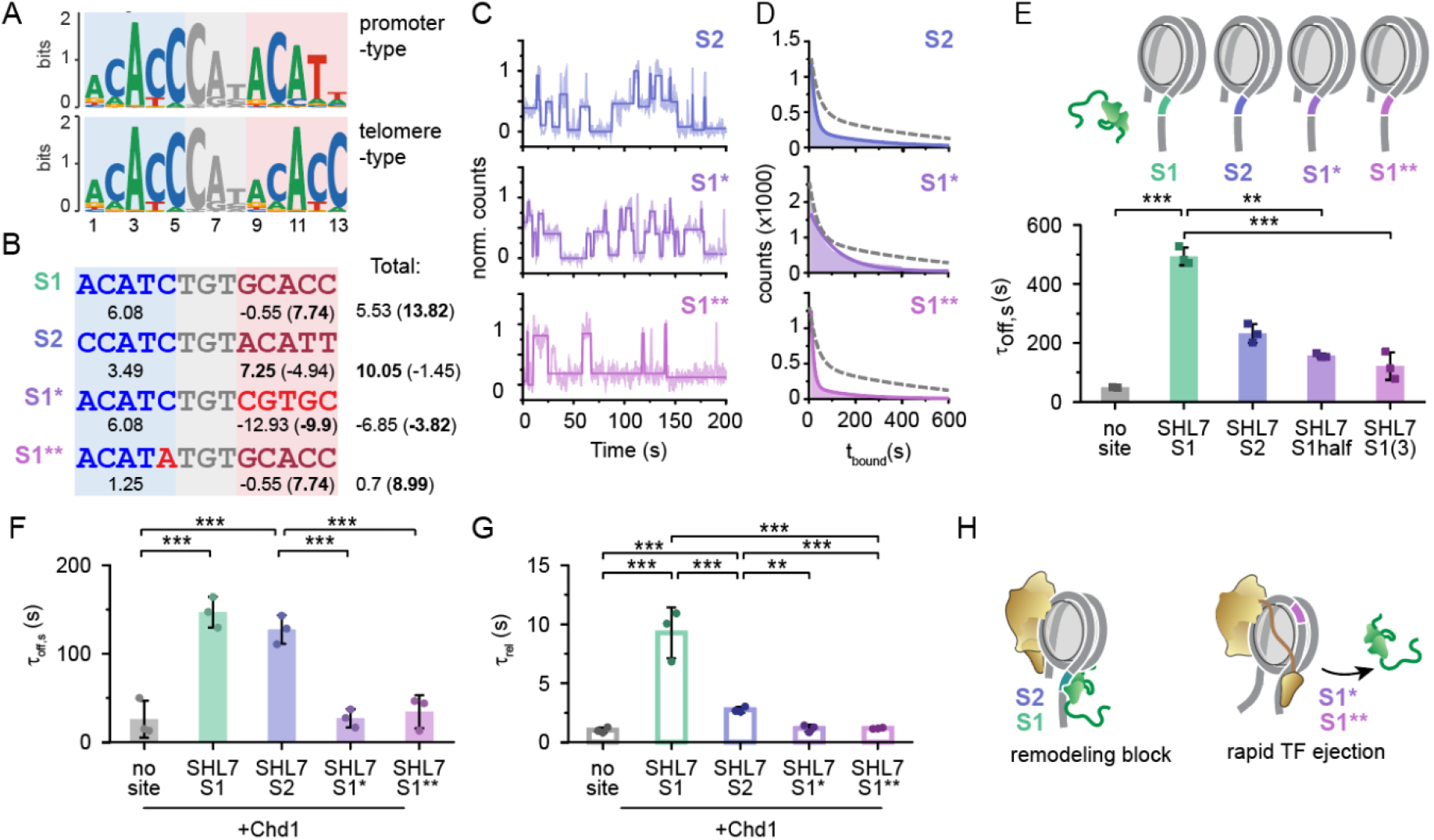
Rap1 site affinity gates remodeling block. **A)** Sequence logos for promoter- and telomere-type Rap1 sites. **B**) Rap1 binding sites used in this study. S1 and S2 are native sites from the RPL30 promoter. S1* and S1**: mutated S1 variants (mutated bases in red). Numbers are scores for each half-site against promoter-type or (in parentheses) telomere-type matrix; Total: sum for full site. Bold: better-matching motif type. **C**) Representative single-molecule fluorescence traces of Rap1 binding to nucleosomes carrying S2, S1* or S1** at SHL7. Dark lines: step-fit. **D**) Cumulative histograms of Rap1 binding events for indicated nucleosomes. Fit: double-exponential function. Dashed grey line: S1 binding dynamics. **E**) Specific Rap1 dissociation time constants, τ_off,s_, for nucleosomes with no site or with indicated site. **F**) Residence times as in (E) in the presence of Chd1. **G**) Comparison between remodeling delay of nucleosomes with no site or with indicated sites at SHL7 in the presence of Rap1. **H**) Model where Rap1 bound tightly to S1 or S2 at the nucleosome DNA entry site blocks Chd1 remodeling. Rap1 on weaker (S1*, S1**) is rapidly ejected by Chd1. **E**–**G**) See **Supplementary** Fig. 6 for additional FRET traces, FRET histograms for data in G). See **Supplementary** Fig. 4**-5** for additional traces and individual binding histograms for data. n = 3 for all experiments. Error bars are SD; statistical testing: one-way ANOVA with Tukey’s multiple comparison test. *P < 0.05, **P < 0.01, and ***P < 0.001.

We then performed single-molecule Rap1 binding experiments (**Figure 5C**), obtaining binding time histograms (**Figure 5D**), allowing us to determine specific Rap1 residence times for the different site variants. This analysis showed a gradual decrease in binding strength going from S1 to S2, S1* and finally S1**, with residence times decreasing from 493 ± 30 s (S1), 232 ± 32 s (S2), 157 ± 7 s (S1*), to 121 ± 47 s (S1**) (**Figure 5E**). In the presence of Chd1, the picture changed: here, only the stronger S1 and S2 sites showed measurable binding with residence times > 120 s for both sites, whereas the mutated S1* and S1** lost all detectable Rap1 binding over a no-site background (**Figure 5F**). Similarly, of the sites tested, only S1 and S2 detectably delayed remodeling when positioned at the nucleosome edge, and the effect of S2 was smaller than that of S1 (2.7-fold vs. 9.3-fold). S1* and S1** did not significantly affect Chd1 activity (**Figure 5G**).

Together, these data show that Rap1 can compete with Chd1 only at strong sites, such as the native S1 and S2 motifs. At the weakened S1* and S1** sites, Rap1 binding was no longer detectable over the motif-free background in the presence of Chd1. Here, remodeling proceeded unimpeded, even though Rap1 bound these motifs with residence times exceeding 100 s in the absence of Chd1. These findings suggest that a remodeler competing with a TF for nucleosomal motifs can gate TF binding at degenerate sites, converting a smooth affinity profile into a switch-like response and thereby restricting stable TF occupancy to high-affinity sites.

### Chd1 depletion allows Rap1 at ectopic motifs to activate cryptic transcription

In yeast, Chd1 has been shown to suppress cryptic transcription initiation by maintaining regular nucleosome arrays across gene bodies.^53^ Our in vitro findings show that competition with remodelers restricts TFs to their functional sites suggesting an additional mechanism: by preventing TF binding at ectopic sites within gene bodies, Chd1 may keep these factors from activating cryptic transcription. We therefore asked whether Chd1 prevents Rap1 from stimulating cryptic transcription, and whether depleting Chd1 relieves this restriction.

To test this hypothesis, we adapted a cryptic transcription reporter system based on a well-described cryptic promoter within the *FLO8* locus^54,87,88^ (**Figure 6A**). This cryptic promoter contains a TATA consensus motif located in the 3′ portion of the *FLO8* coding sequence. By inserting a fluorescent protein (sfGFP^89^) out of the reading frame from the FLO8 transcript after the identified cryptic transcription start site^54^, cryptic transcription can be monitored as a fluorescence readout. We thus generated a series of constructs: the FLO8-reporter alone; the reporter with the S1 Rap1 site inserted into the nucleosome upstream of the TATA box (**Figure 6A**); and the reporter carrying an extended segment of the RPL30 promoter, with or without Rap1 site S1, upstream of the cryptic promoter (**Supplementary Table 5-6**). The RPL30-containing construct would provide further context, including binding sites for TFs that cooperate with Rap1.^9^ We further generated yeast strains having their native Chd1 gene fused to an auxin-inducible degron (AID) tag,^90,91^ allowing Chd1 depletion by auxin addition (**Supplementary Fig. 7A-B**, **Supplementary Table 7**), altering the nucleosome distribution across the locus (**Supplementary Fig. 7C**).^77^ The four FLO8 cryptic reporters were integrated in the yeast genome and proper insertion of the construct was verified by sequencing.

**Figure 6.**
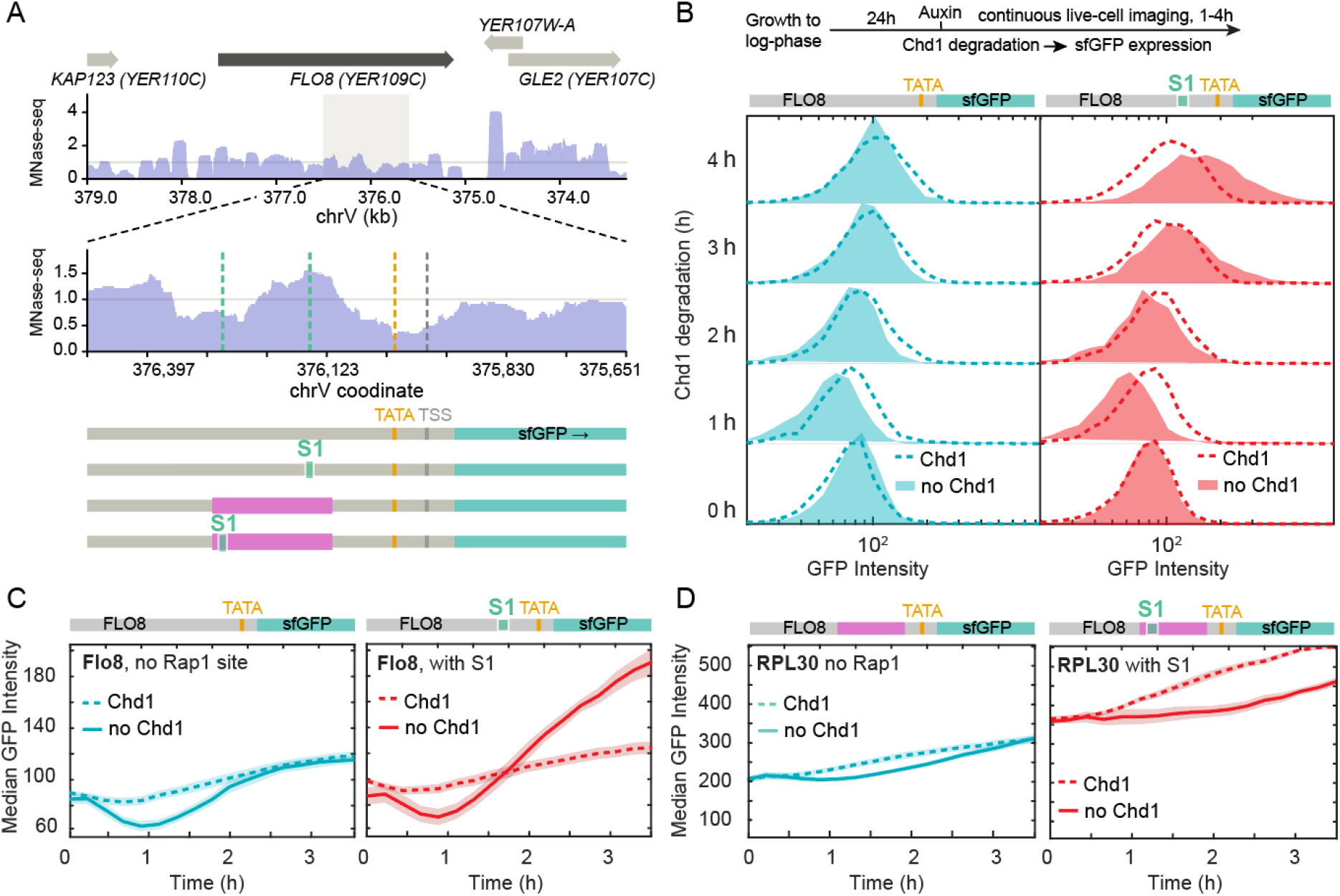
Ectopic Rap1 site needs Chd1 depletion to drive cryptic transcription. **A**) Reporter design at the FLO8 cryptic intragenic promoter. Top: genome browser view of chrV, with nucleosome occupancy by MNase-seq^93^. Middle: MNase-seq over the 3′ part of *FLO8*. Green lines: S1 insertion sites; orange line: cryptic TATA box; grey line: cryptic TSS. Bottom: reporter constructs, ± S1 and ± RPL30 promoter segment. For sequences see **Supplementary Table 5. B**) Chd1 depletion time course. Top: experimental scheme (for details see text). Bottom: GFP intensity histograms for the FLO8 reporter without a Rap1 site (left, blue) and with S1 (right, red). Dashed outlines: untreated cells (Chd1 present). Filled: auxin-treated cells (Chd1 depleted). **C**) Median GFP intensity over time after auxin addition for the FLO8-reporter without a Rap1 site (left) and with S1 (right). Dashed lines: Chd1 present. Solid lines: Chd1 depleted. The line represents the mean of 6 biological replicates and the shaded areas indicate SEM. See time traces for control constructs in **Supplementary** Figure 7**. D**) As in C), for the RPL30 promoter segment inserted into FLO8 without a Rap1 site (left) or with S1 (right).

Cells were cultivated for 24h in log-phase before treatment with auxin or DMSO (control), followed by quantification of sfGFP fluorescence by time-lapse microscopy for 4 hours (**Figure 6B**). In the presence of Chd1, yeast cells carrying the FLO8-reporter alone or with the reporter containing the S1 Rap1 showed fluorescence levels close to the autofluorescence of the cells, showing that Chd1 was effective in suppressing cryptic transcription at the FLO8 locus (**Figure 6B**, dashed lines). Auxin addition, and thus Chd1 depletion, resulted first in a short-time loss in signal in all conditions. Of note, this signal change was also observed for cells without the reporter (**Supplementary Fig. 7D**), and is thus due to nonspecific effects of auxin treatment. At longer timepoints, for cells containing the FLO8-reporter alone, sfGFP expression was not detected (**Figure 6B,C**, left panels), demonstrating that loss of Chd1 alone is not sufficient to induce cryptic transcription. In contrast, cells carrying the reporter containing an ectopic Rap1 motif showed strong sfGFP induction at the 2-4 h timepoint (**Figure 6B,C**, right panels). When considering reporters containing an extended RPL30 promoter segment, even in the absence of a functional Rap1 motif, sfGFP expression was observed and Chd1 depletion did not further activate transcription (**Figure 6D**). In fact, for reporters containing RPL30 and a Rap1 motif, Chd1 depletion reduced activation of the reporter, albeit at a high overall level. (**Figure 6D**).

Together, these results show that loss of Chd1 allows Rap1 to target a closed, ectopic site and activate transcription, whereas in the presence of Chd1 this initial access is blocked, thus consistent with Chd1 gating Rap1 access in living yeast cells. In contrast, in the context of ongoing transcription, loss of remodeling may impair constitutive gene expression.^29,92^

## Discussion

Chromatin remodelers and transcription factors together control transcriptional fidelity, and the underlying mechanisms arise from their direct interactions on nucleosomal substrates. Previous ensemble studies have shown that transcription factors influence chromatin remodeling.^61,65^ Factors such as Reb1, Cbf1 or the bacterial Lac repressor (LacI) bias Chd1-mediated sliding away from the occupied DNA region, demonstrating that transcription factor binding can define nucleosome positioning boundaries.^40,62,94^ Different remodelers respond to bound factors in distinct ways: ISWI-type remodelers treat transcription factors as fixed barriers and position nucleosomes relative to them, whereas SWI/SNF-type remodelers can move nucleosomes over bound TFs, which may be evicted in the process.^65^ However, TFs may influence remodeling direction, as shown for Rap1 biasing RSC directionality,^10^ or for the human BAF complex whose directionality can be controlled by Oct4/Sox2 bound on the nucleosome.^66^ However, how a transcription factor behaves while it directly encounters an active remodeler on the nucleosome has remained largely unexplored.

Here, we have developed a multi-color FRET and colocalization single-molecule assay allowing us to observe nucleosome sliding and Rap1 binding simultaneously on individual nucleosomes. Using this system, we show that Rap1 directly regulates both the efficiency and direction of Chd1-mediated nucleosome sliding, that Chd1 limits Rap1 residence times, and that the outcome of this interplay depends on where Rap1 binds relative to the nucleosome and on its affinity for the motif.

When Rap1 is positioned at the entry side of the nucleosome (SHL7), remodeling is strongly delayed, consistent with previous studies showing that a DNA-bound factor can act as a barrier to Chd1-mediated remodeling.^40^ Importantly, our data show that Rap1 at this position dissociated significantly faster in the presence of Chd1 than in its absence. This indicates that the remodeler is competing with Rap1 for DNA access. This competition does not require active ATP hydrolysis as Chd1 bound in the presence of non-hydrolyzable ATP analogs results in similarly shortened Rap1 residence times. We therefore propose that Rap1 bound at the nucleosome edge interferes with DBD engagement with entry DNA, preventing formation of a productive remodeler conformation.^42,43,47^

In contrast, when the Rap1 binding site is moved to the exit side of the nucleosome, remodeling becomes more efficient and starts more rapidly after Chd1 binding. Although Chd1 still shortens Rap1 residence times, they remain long relative to the time required for remodeling, so Rap1 can stay bound throughout sliding as its motif is moved away from the nucleosome. We propose that this stimulation arises from Rap1 biasing the DBD away from exit DNA and toward entry-side engagement, thereby favoring a productive remodeling configuration,^43^ and preventing the adoption of an inhibited state.^79^

Finally, when a Rap1 motif is placed at nucleosome internal positions, such as SHL2 or SHL-2, bound TFs did not significantly affect Chd1 remodeling activity. Moreover, Rap1 was not displaced during active remodeling. Thus, Chd1 and internally bound TFs can bypass each other during remodeling. Consistent with this, Rap1 residence times at SHL2 were not reduced in the presence of Chd1, but instead increased. This behavior can be rationalized by a model in which remodeling repositions the Rap1 motif toward the nucleosomal exit site, allowing the TF to fully engage its site and bind more stably.

Together, our findings suggest a kinetic capture mechanism: Chd1 continually moves nucleosomes back and forth along the DNA,^73^ and initial TF binding to a nucleosome-occluded motif does not inhibit remodeling. Once the nucleosome has been moved off the motif, however, continued Rap1 occupancy allows remodeling to proceed away from the site while disfavoring reversal of nucleosome movement back onto it. This behavior also highlights a key property of Rap1 as a pioneer transcription factor: it can access its motif and retain binding within a dynamic nucleosomal context. Our and related observations^40,66^ further suggest that DNA-bound factors such as Rap1 do not act as simple steric obstacles, but modulate remodeler activity by interfering with specific DNA interactions required for remodeling.

TF binding motifs exist on an affinity spectrum, where individual base variants or mismatches determine the overall motif strength.^95,96^ For a series of motif variants and in the absence of remodeling, Rap1 residence times decrease gradually with reduced binding-site strength. However, in competition with Chd1, Rap1 residence times show a threshold-like behavior: Only the stronger, naturally occurring Rap1 motifs significantly delay remodeling, and show prolonged Rap1 binding. In contrast, weaker sites have little to no effect on Chd1 activity. Although Rap1 binds these motifs for more than 100 s in the absence of remodelers, its residence times are indistinguishable from background non-specific DNA binding in the presence of Chd1. This suggests that below a certain affinity threshold, Rap1 is no longer able to access DNA under competition with other factors such as Chd1.

This behavior may help to explain the difference between the large number of potential Rap1 binding sites predicted from sequence and the more limited set of occupied sites observed in vivo^8,9^. While many genomic sequences may resemble Rap1 motifs, weaker sites are not stably bound in the presence of competing factors and ongoing remodeling, and therefore do not contribute significantly to genome regulation. Consistent with this idea, chromatin remodelers can regulate transcription factor “motif sampling” genome-wide. Indeed, this has also been shown for other remodelers. Chd4, for example, limits TF access by positioning nucleosomes over their binding sites, thereby reducing their residence time on chromatin, and its depletion leads to redistribution of TF binding toward less specific sites^55,56^. Along similar lines, depletion of the SRCAP remodeler in mouse embryonic stem cells resulted in an increase of the binding frequency of the TF NANOG.^97^ In light of our results, these effects could indicate that weaker motifs, normally outcompeted by remodeler binding, become accessible. Together with these cellular studies, our direct single-molecule investigations suggest that remodelers can effectively filter out low-affinity binding sites, allowing only sufficiently strong sites to persist and function in the cellular context.

In budding yeast, active genes exhibit a characteristic chromatin architecture with an NDR at promoters followed by a phased nucleosome array across the coding region.^93,98^ Rap1 binding is instrumental for the formation of such promoter NDRs.^4,10,77^ It can bind motifs even when occupied by a nucleosome, albeit with a loss in overall affinity.^10^ When bound, a remodeler such as Chd1 can slide nucleosomes away from the site, bypassing Rap1 on the way, increasing local motif accessibility and stabilizing Rap1 association. Stably bound Rap1 subsequently acts as a barrier to nucleosome repositioning back over its site, contributing to maintenance of the NDR.

At the same time, the interaction can also be viewed from a competitive perspective. Transcription factor occupancy within gene bodies can directly stimulate cryptic transcription initiation, observed for example for Gcn4.^99^ A key function of Chd1 is to maintain nucleosome spacing within the gene body^33,34,53^, and its loss creates opportunities for ectopic TF binding. Indeed, Chd1-mediated nucleosome repositioning may remove Rap1 from off-site motifs and thereby suppress aberrant transcription initiation within gene bodies. We observe this effect, as an ectopic Rap1 motif in the *FLO8* gene can only drive expression of a reporter gene when Chd1 is depleted. Conversely, at its genuine promoter sites, Rap1 can itself suppress cryptic transcription by enforcing transcriptional directionality through cooperation with chromatin remodelers such as RSC.^57^ Thus, chromatin remodelers and transcription factors act together to control transcriptional fidelity.

## Limitations of the study

While we can directly image Rap1 remaining bound on the nucleosomes containing a motif at SHL2 during active remodeling, our data do not reveal the molecular basis of this bypass, which may involve additional, as yet uncharacterized Rap1-nucleosome contacts or binding modes. Structural studies of Rap1-Chd1-nucleosome complexes may be required to resolve this issue. This being a mostly in vitro study, further systematic experiments are required in vitro and in cells to directly pinpoint a cellular threshold for affinity for Rap1 above which it affects remodeling. Our results with the extended RPL30 promoter sequence indicate that features beyond the core motif, such as flanking sequences, or binding motifs for collaborating TFs, can contribute substantially to the effect of Rap1 on remodeling and chromatin invasion. Thus, in cells, motif affinity alone may not fully predict the outcome of TF-remodeler interplay. Finally, further studies will be required to determine to what extent the principles described here apply to other TF-remodeler pairs, and which properties of each partner govern their interplay.

## Author contributions

Conceptualization, B.F., Y.B., and M.M.; Methodology, B.F., Y.B., and M.M.; Investigation, Y.B., S.M., E.M., A.T., and C.D.; Formal analysis, Y.B., E.M., S.M., S.P., and B.F.; Resources, P.B. and M.D.; Writing – original draft, Y.B. and B.F.; Writing – review & editing, all authors; Funding acquisition, B.F., D.S., and S.P.; Supervision, B.F., D.S., and S.P.

## Acknowledgments

We thank Dr. Daeyoup Lee for the Chd1-AID strain. YB, EM, PB and BF thank the Swiss National Science Foundation (Grants 216097, 239822, 200604) and EPFL for financial support. MD was supported by the Boehringer Ingelheim Fonds (BIF). SM and SP thank the Swiss National Science Foundation (Grant 320030-231544) and the University of Lausanne for financial support. AT thanks the Swiss National Science Foundation (Grant 310030-212197). SM and SP thank Yves Dusserre and Vincent Vincenzetti for technical support. We thank Dr. Babatunde Ekundayo for comments on the manuscript.

