## Supplementary material for "Chd1 refines site selection by the Rap1 transcription factor through position-dependent interplay on nucleosomes": Methods and Supplementary Information

#### Fluorescent oligonucleotide preparation and DNA substrates

DNA fragments were amplified by PCR using primers containing the required site-specific modifications. The forward primer carried a 5′ biotin for surface immobilization; reverse primers were unlabeled or contained an internal primary-amine modification for Cy3B labeling. Amine-modified oligonucleotides were twice ethanol precipitated, then 5–10 nmol was dissolved in 50 μL sodium tetraborate buffer (pH 8.5) and reacted overnight at 25°C, 300 rpm in the dark with 5–10 molar equivalents of NHS-ester fluorophore (Cy3B or Alexa Fluor 647). Products were monitored and purified by reverse-phase HPLC using an InertSustain C18 column (3 μm, 4.6 × 150 mm; 1 mL/min; 260 nm detection), precipitated to remove dye and solvent, and stored at −20°C. Full nucleosome DNA sequences for SHL7-S1, SHL7-S2, SHL7-S1half, SHL7-S1(3), SHL2-S1, SHL−7-S1 and no-site constructs are shown in **Supplementary Table 1**.

#### Recombinant histone expression and purification

Individual human histones in pET15b were expressed in BL21(DE3) pLysS cultures in LB with 100 μg/mL ampicillin and 35 μg/mL chloramphenicol. At OD600 ≈0.6, expression was induced with 0.5 mM IPTG for 3 h at 37°C. Pellets were resuspended in 20 mM Tris (pH 7.5), 1 mM EDTA, 200 mM NaCl, 1 mM β-mercaptoethanol and protease inhibitors; cells were lysed by freeze–thaw and sonication. Inclusion bodies were washed with and without 1% Triton, solubilized in 6 M guanidine hydrochloride and dialyzed into 7 M urea buffer. Histones were purified by cation-exchange chromatography (HiTrap SP HP 5 mL), analyzed by SDS–PAGE, dialyzed into water, lyophilized and further purified by preparative reverse-phase HPLC. Purified proteins were aliquoted and stored at −80°C.

#### Histone fluorescent labeling

Cysteine-containing H2A (N110C) histone (up to 2 mg) was dissolved in 200 μL PBS (pH 7.4) and reduced with 100-fold molar excess freshly prepared TCEP for 3 h at 25°C with shaking. Reduction was checked by reverse-phase HPLC and LC–MS. Maleimide-conjugated dye Alexa Fluor 647 (typically 5–10 equivalents) was added; pH was adjusted to 7.0–7.5 and the mixture incubated overnight at 4°C in the dark. Labeling was assessed by HPLC and LC–MS. Labeled histones were purified by semi-preparative C18 reverse-phase HPLC (0–70% acetonitrile over 60 min), lyophilized and stored at −20°C.

#### Histone octamer refolding and purification

Histones were separately solubilized at approximately 2 mg/mL in 6 M guanidine-HCl, 20 mM Tris-HCl (pH 7.5), and 5 mM DTT for 10 min. Following clarification, histones were mixed at a ratio of 2:2:2:1:1 for H3, H4, H2B, H2A, H2A-A647 and dialyzed at 4°C through three changes of refolding buffer (2 M NaCl, 10 mM Tris-HCl pH 7.5, 1 mM EDTA, 1 mM DTT). Composition was checked by analytical reverse-phase HPLC. Refolded octamers were purified through SEC FPLC on a Superdex 200 10/300 GL column in refolding buffer at 0.5 mL/min; fractions were evaluated by 15–17% SDS–PAGE. Octamers were concentrated to 40–50 µM, quantified by $A_{280}$, mixed with glycerol to 50% (v/v) and stored at −20°C.

#### Mononucleosome reconstitution

Approximately 2 µg DNA was mixed with histone octamers at an empirically optimized 1:1–1:2 DNA:octamer molar ratio in 20 µL of 10 mM Tris-HCl (pH 7.5), 1 mM EDTA and 2 M NaCl. Salt concentration was reduced by dropwise dialysis into 20 mM NaCl, 10 mM Tris, 1 mM EDTA, followed by final dialysis into 10 mM Tris, 1 mM EDTA and 10 mM NaCl. Samples were centrifuged at 20,000 × g for 10 min at 4°C and the supernatant retained. Assembly quality was assessed on 5% native PAGE in 0.5× TB at 150 V for 45 min on ice.

#### Chd1 expression and purification

Strep–MBP–TEV–Chd1 was cloned in pACEBac1 and expressed in Sf9 cells infected at 2–2.5 × $10^6$ cells/mL; cultures were incubated for 3 days at 27°C. Cells were harvested at 1,500 × *g*, 20 min, 4°C, resuspended in PBS/protease inhibitors and frozen at −80°C. Approximately 12–15 g pellets were lysed in 36 mL of 200 mM KCl, 2 mM DTT, 100 mM Tris-HCl pH 7.5, 50 mM magnesium acetate, 0.1% NP-40, protease inhibitors, 1 mM PMSF and DNase I. Lysates were clarified by ultracentrifugation and 5 µm filtration, applied to a StrepTrap column, washed in 200 mM KCl, 10 mM HEPES pH 7.6, 50 mM magnesium acetate and 5 mM β-mercaptoethanol, then eluted with 2.5 mM desthiobiotin. MBP was cleaved with TEV at 4°C; Chd1 was further purified on Superose 6 10/300 GL at 0.4 mL/min, analyzed by SDS–PAGE and quantified at A280 ($\varepsilon_{280}$ = 166,425 $M^{-1}$ $cm^{-1}$).

#### Rap1 expression, purification and labeling

Strep–MBP–TEV–Rap1–Halo was expressed in baculovirus-infected Sf9 cells and purified by StrepTrap chromatography as described for Chd1. Following TEV cleavage at 4°C, Rap1–Halo was incubated with Alexa Fluor 488 HaloTag dye at a 1:2 protein:dye molar ratio for 7 h at 4°C. Labeled protein was purified by Superose 6 10/300 GL size exclusion at 0.4 mL/min and quantified by UV absorbance; labeling efficiency was typically >90% (Rap1 $\varepsilon_{280}$ = 107,065

$M^{-1}$ $cm^{-1}$; Alexa488 $\varepsilon_{488}$ = 73,000 $M^{-1}$ $cm^{-1}$). Rap1–JF549 was also used for colocalization binding measurements and was labeled the same way as the Alexa Fluor 488 variant.

#### Bulk Chd1 remodeling assay

Reactions (100 µL) contained 20 nM mononucleosomes, Rap1 at a 10:1 Rap1:nucleosome ratio where indicated, Chd1 at a 0.5:1 Chd1:nucleosome ratio and 1 mM ATP in 10 mM Tris (pH 7.4), 150 mM KCl, 3 mM $MgCl_2$ and 0.1 mg/mL BSA. Components were added in the order nucleosomes, Rap1, Chd1 and ATP; reactions proceeded at 30°C for 10, 30, 60, or 90 min. Ten-microliter aliquots were mixed with glucose to 8% final concentration and resolved by 5% native PAGE in 1× TBE at 150 V for 35–45 min on ice.

#### Mass photometry measurements

Mass photometry measurements were performed on a Refeyn TwoMP instrument using uncoated glass slides with 6 well cassettes. Rap1 and Chd1 stock solutions (700 nM and 1 mM respectively) were diluted 1/100 in buffer (10 mM Tris pH 7.5, 50 mM KCl, 1.5 mM MgCl2, supplemented with BSA) and 2 µL for Rap1 or 1 µL for Chd1 were added to 18 µL of buffer on the slide right before measuring for one minute. Results were integrated and analyzed with the DiscoverMP software.

#### Electrophoretic mobility shift assays

DNA substrates containing the Rap1 S1 binding site were incubated with increasing concentrations of Rap1 (0, 1, 2, 4, 8, 16, 32, and 64 nM) in 1× EMSA buffer (25 mM HEPES, pH 7.5, 65 mM KCl, 5% glycerol, 0.0025% Tween-20, 1 mM Trolox, 1.6% glucose, and 0.5 mg/mL BSA). Reactions were incubated for 10 min at room temperature. Sucrose was added before loading, and free DNA and Rap1–DNA complexes were separated by 5% native polyacrylamide gel electrophoresis in TBE buffer. DNA and protein–DNA complexes were visualized by fluorescence imaging.

#### Flow chamber preparation and surface passivation

Glass coverslips (24 × 40 mm, #1.5) and drilled slides (76 × 26 mm) were sonicated in 10% Alconox, acetone and ethanol (20 min per step), subjected to piranha etching (25% of 30% $H_2O_2$ and 75% $H_2SO_4$) for at least 2 h, rinsed thoroughly, sonicated in acetone and silanized with 2% APTES in acetone for 15 min. Slides and coverslips were assembled with 0.12 mm double-sided tape, epoxy-sealed and equipped with pipette-tip reservoirs. Surfaces were PEGylated for 3 h using 5000 Da mPEG-SVA and biotin-mPEG-SVA in sodium tetraborate buffer (pH 8.5).

#### Single-molecule fluorescence microscopy and remodeling

Experiments were conducted in PEG-passivated chambers using a micro-mirror TIRF microscope (MadCityLabs), 488, 532 and 640 nm Coherent OBIS lasers, Nikon CFI Apochromat TIRF 100×/1.49 NA objective, Andor iXon Ultra EMCCD camera and custom LabVIEW software. Imaging buffer comprised 40 mM KCl, 50 mM Tris, 5 mM $MgCl_2$, 2 mM Trolox, 2 mM nitrobenzyl alcohol, 2 mM cyclooctatetraene, 3.2% glucose and glucose oxidase/catalase oxygen scavenging reagents; BSA (0.1 mg/mL) minimized nonspecific adsorption. Chambers were washed with water and T50 (50 mM NaCl, 10 mM Tris-HCl pH 7.5), incubated with BSA, then NeutrAvidin. Biotinylated fluorescent nucleosomes were immobilized and excess substrate washed out. Rap1-A488 (500 nM) was injected and bound to nucleosomes for 5 min, followed by a wash step with 100 uL imaging buffer (for experiments SHL7 S1, S2, S1*, S1**, SHL-7 S1) or omitting the wash step (SHL2 S1, SHL-2 S1). Then, Chd1 (20 nM) and freshly prepared ATP (~1 mM final) were introduced during imaging. Sequential 488, 532 and 640 nm excitation pulses were 100 ms each, separated by 10 ms intervals, for 1,500 frames; a subsequent 300 s continuous-illumination period provided fluorescence baselines. Under 532 and 640 nm excitation, the effective frame time was 110 ms. To reduce photobleaching of the Rap1 label, 488 nm excitation was kept at low power, and consecutive frames were averaged, giving an effective frame time of 4.2 s.

#### Single-molecule Rap1 colocalization experiments

Unlabeled DNA carrying 5′ biotin and nucleosomes labeled only on the octamer with Alexa647 were immobilized on PEG-passivated surfaces. After further BSA passivation (1 mg/mL, 15 min), Rap1–JF549 (~500 nM) was introduced in the imaging buffer. Each imaging cycle began with 100 ms of 640 nm excitation to localize nucleosomes, a 5 ms dark interval, then 50 repeats of 100 ms 532 nm excitation and 400 ms darkness to monitor Rap1 binding while reducing photobleaching, resulting in an effective frame time of 500 ms. Movies were recorded for 1,800 s per field of view.

#### Yeast strain and plasmid construction

To test the expression level from the FLO8 cryptic promoter[54], the *FLO8* locus (-1000 to 1729) was cloned in a pSIV-LEU[100] followed by the sfGFP sequence encoded in the +1 frame. The S1 Rap1 site was introduced at position 1479 from the *FLO8* start codon by inserting a synthetic gene fragment between HindIII and EcoRI site. Similarly, the *RPL30* fragments (-366 to -166) with or without the single S1 site introduced in the *FLO8* sequence at position

1324 were synthesized and the synthetic fragments were introduced using the HindIII and EcoRI sites.

A strain containing the CHD1-AID and TIR system (a generous gift from Daeyoup Lee[101]) was mated to a W303 *MATα* strain. Diploids were selected and sporulated to obtain spores without the BAR1::NAT cassette which led to a poor viability of the original strain. This selected strain was transformed with the plasmids containing the four different FLO8-sfGFP constructs for stable integration. Insertion of the constructs in the strains was verified by amplifying by PCR and sequencing a 740 bp fragment starting at position 1162 in the FLO8 sequence and ending into the sfGFP sequence. Two strains with each one of the four plasmids were kept for further analysis.

#### Live-cell imaging

Cells containing the FLO8-sfGFP construct were inoculated in SD-full medium (ForMedium YNB: CYN6510 CSM: DCS0039) and grown overnight in a shaking incubator at 30°C. The next morning, the saturated cultures were diluted to OD 0.025 and grown for 24 hours in log-phase conditions by keeping the OD below 0.4 with multiple dilutions. Before imaging, cells were diluted to OD 0.1 and 200 µl of diluted culture were loaded in the well of a 96-well plate (SwissCI, PS96B-G175) previously coated with Concanavalin A (Sigma-Aldrich, C2010). After 10 minutes of settling time, the culture medium was replaced by fresh SD-full to remove the floating cells. To induce the degradation of CHD1-AID, 60µl of medium with Auxin (IAA, Sigma I2886) was added to the well, to reach a final concentration of 0.5mM.

The cells were imaged on an inverted Nikon Ti2-Eclipse epi-fluorescence microscope placed in an incubation chamber set at 30°C. Three positions were recorded in each well. Every 15 minutes a brightfield and GFP fluorescence image were recorded. After two time points, the 60µl of stimulating medium were added to the desired wells. The images were analyzed with an improved version of YeastQuant[102] using CellPose[103] for the segmentation of the cells in the brightfield images. For each segmented cell, the average intensity in the GFP channel was quantified. All cells (more than 1500) measured at each time point were pooled together to calculate the median of the population. The median of 6 biological replicates obtained with the two strains bearing the same FLO8-sfGFP construct were averaged to generate the **Figure 5C** and **D**. The distribution of fluorescence from one representative replicate was plotted in **Figure 5B**.

### QUANTIFICATION AND STATISTICAL ANALYSIS

#### smFRET image processing and trace selection

Raw movies were separated in ImageJ into Rap1 (488 nm), donor emission under donor excitation, acceptor emission under donor excitation, and direct acceptor-excitation channels. Rolling-ball background subtraction was applied; custom MATLAB routines aligned channels to the Rap1 reference, detected nucleosomes from the initial acceptor image, and extracted donor ($F_D$) and acceptor ($F_A$) intensities. Corrected FRET was calculated as

$$E = (F_A - \beta \cdot F_D) / (F_A - \beta \cdot F_D + \gamma \cdot F_D)$$

where $\beta$ is donor bleed-through and $\gamma$ accounts for relative detection efficiencies; both were determined from acceptor-photobleaching controls. Traces were included in the analysis if they showed (i) a single donor photobleaching step, with at least 5 s of donor emission before and at least 2 s of stable baseline after it; (ii) a total donor-plus-acceptor intensity above 2,000 counts; (iii) an initial FRET efficiency $\geq 0.5$; and (iv) a single acceptor photobleaching step. Because each nucleosome can carry an acceptor on the proximal or distal H2A, or on both, some traces showed two acceptor photobleaching steps. To increase the number of analyzable traces, we retained these if the first acceptor bleaching step caused no detectable change in FRET, whereas dual-acceptor traces in which the first bleaching step changed FRET were excluded. All traces were inspected manually, and population FRET-versus-time histograms were generated from the accepted traces.

#### Remodeling onset and blocked fraction

FRET trajectories were step-fitted; the first downward transition to FRET $<0.4$ was taken as remodeling onset, measured relative to remodeler injection. Pooled onset delays were fitted with

$$y(t) = y_0 \cdot [1 - \exp(-t / \tau)]$$

where $\tau$ is the characteristic remodeling-delay constant. FRET kymographs were generated by combining traces as rows, cropping the first 10 s of injection/mixing and sorting by the first downward FRET step. The fraction scored as non-remodeled was the number of traces without a downward fitted step divided by the total number analyzed; traces beginning below approximately 0.4 FRET were excluded. Normalization: For each separate buffer and Chd1 aliquot, we measured Chd1 activity in the absence of Rap1 alongside any other experiment. We then normalized each survival time measured with Rap1 to the matching Rap1-free reference

$$\tau_{rel} = \tau_{+Rap1} / \tau_{-Rap1}$$

#### Rap1 dissociation kinetics

For colocalization analysis, nucleosome and Rap1 fluorescence channels were separated and background-corrected in ImageJ. An average projection of the nucleosome channel was used to identify immobilized nucleosome positions, and fluorescent beads were used for channel registration in MATLAB. Rap1 fluorescence intensity traces were extracted at nucleosome coordinates, yielding approximately 500–1,000 traces per field of view. Binding events were identified using step-fitting algorithms, and Rap1 residence times ($t_{bound}$) and waiting times ($t_{unbound}$) were extracted.

For Rap1 binding experiments performed in the absence of nucleosome remodeling, cumulative distributions of binding and dissociation times were fitted with bi-exponential functions

$$y(t) = A_1 \cdot exp(-t/\tau_1) + A_2 \cdot exp(-t_2/\tau_2)$$

The shorter-lived component ($\tau_1$) was attributed to nonspecific binding, whereas the longer residence-time constant ($\tau_2$) was used to characterize specific Rap1 binding to nucleosomes ($\tau_{offs,s}$, after photobleaching correction, see below). For Rap1 residence times measured during Chd1-mediated nucleosome remodeling, cumulative distributions were fitted with a mono-exponential function, which adequately described the experimental data. Due to the lower temporal resolution of these measurements, binding events lasting approximately 4 s or less could not be reliably detected. As these short-lived events were attributed to nonspecific binding, their exclusion was not expected to affect the interpretation of specific Rap1 binding kinetics.

#### Photobleaching measurements and correction of Rap1 residence times

To distinguish Rap1 dissociation from fluorophore photobleaching, control measurements were performed separately for Rap1–JF549, used in single-molecule binding/colocalization experiments, and Rap1–Alexa488, used to monitor Rap1 during smFRET remodeling experiments. The two fluorophores were analyzed under their respective experimental illumination schemes. Each labeled Rap1 variant was reacted with NHS–biotin at a protein:NHS–biotin molar ratio of 1:10 in 0.1 M sodium tetraborate ($Na_2B_4O_7$), pH 8.0. Excess NHS–biotin was removed using 3 kDa molecular-weight-cutoff spin columns, and samples were exchanged into Rap1 storage buffer. Biotinylated proteins were immobilized in PEG–biotin-functionalized flow chambers, and unbound proteins were washed away. Immobilized Rap1–Alexa488 was imaged using the excitation sequence applied in smFRET remodeling experiments; immobilized Rap1–JF549 was imaged using the illumination conditions of the colocalization experiments. Fluorescence intensity traces were extracted as described above, and disappearance of the signal from immobilized proteins was attributed to photobleaching. The characteristic bleaching lifetime ($\tau_{\text{bleach}}$) was determined from the fluorescence survival measurements. The corresponding bleaching rate was calculated as $k_{bleach} = 1 / \tau_{\text{bleach}}$. For the binding and remodeling datasets, the observed Rap1 residence time ($\tau_2$) was converted to an apparent dissociation rate, $k_{off} = 1 / \tau_2$. Assuming that dissociation and photobleaching are independent first-order processes, $k_{obs} = k_{off} + k_{bleach}$ ; hence, the photobleaching-corrected dissociation rate was calculated as $k_{off} = k_{obs} - k_{bleach}$. Where reported as a corrected residence time, $\tau_{corr,s} = 1 / k_{off}$ . Fluorophore- and illumination-specific bleaching rates were used for the respective datasets to permit comparison of Rap1 dissociation kinetics across the two experimental modalities.

### Supplementary information

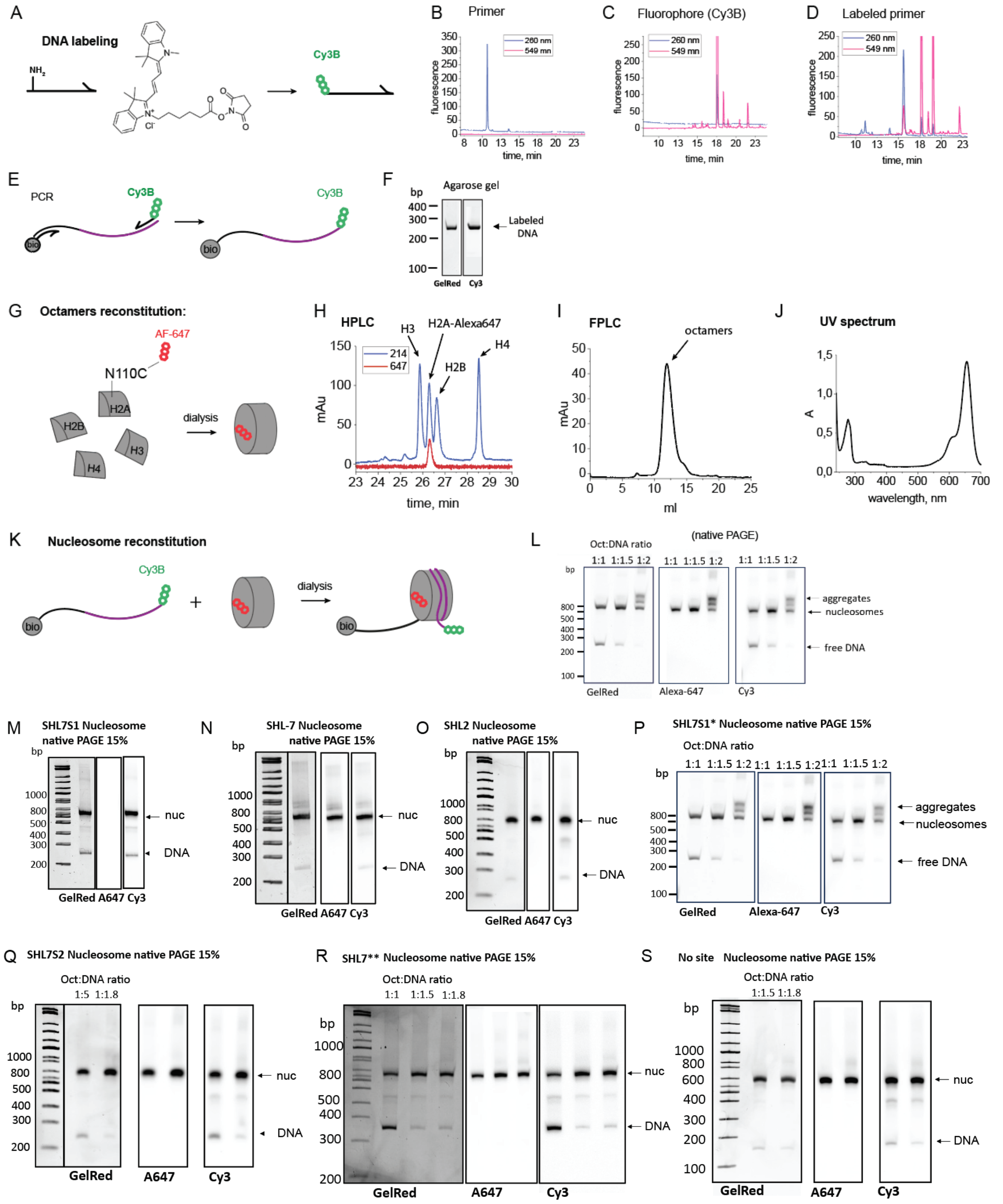



**Supplementary Figure 1. Preparation of fluorescently labeled DNA and nucleosomes**. (**A**) Scheme of DNA labeling. An amine-modified primer was conjugated to Cy3B NHS ester. (**B–D**) RP HPLC chromatograms of the unlabeled primer (B), free Cy3B (C), and the labeling reaction (D), monitored at 260 nm (DNA) and 549 nm (Cy3B). (**E**) Scheme of PCR amplification of the 250-bp nucleosome DNA template using a 5′-biotinylated primer and the Cy3B-labeled primer. (**F**) Agarose gel of the PCR product, imaged after GelRed staining (left) and by Cy3 fluorescence (right). (**G**) Scheme of histone octamer reconstitution. H2A N110C was labeled with Alexa Fluor 647 maleimide and refolded with H2B, H3 and H4 by dialysis. (**H**) RP-HPLC analysis of histone mixture monitored at 214 nm (protein) and 647 nm (Alexa Fluor 647). (**I**) Size-exclusion chromatography of refolded octamers. (**J**) UV-Vis absorption spectrum of labeled octamers (labeling efficiency 100% due to use of HPLC-labeled modified H2A) (**K**) Scheme of nucleosome reconstitution by [salt-gradient] dialysis. (**L**) Native PAGE of nucleosome reconstitutions at octamer:DNA ratios of 1:1, 1:1.5 and 1:2, imaged after GelRed staining and by Alexa Fluor 647 and Cy3 fluorescence. Free DNA, nucleosomes and aggregates are indicated. **M–S**) Native PAGE of nucleosomes reconstituted by salt-gradient dialysis from Alexa Fluor 647-labeled octamers and Cy3B-labeled DNA, for each positioning construct used in this study. Each gel is shown imaged with GelRed (DNA), in the Alexa Fluor 647 channel (histones) and in the Cy3 channel (labeled DNA strand). **M**) Nucleosome with S1 at SHL7, **N**) nucleosome with S1 at SHL-7, **O**) nucleosome with S1 at SHL2, **P**) nucleosome with S1* at SHL7, **Q**) nucleosome with S2 at SHL7, **R**) nucleosome with S1** at SHL7, **S**) nucleosome without Rap1 site.

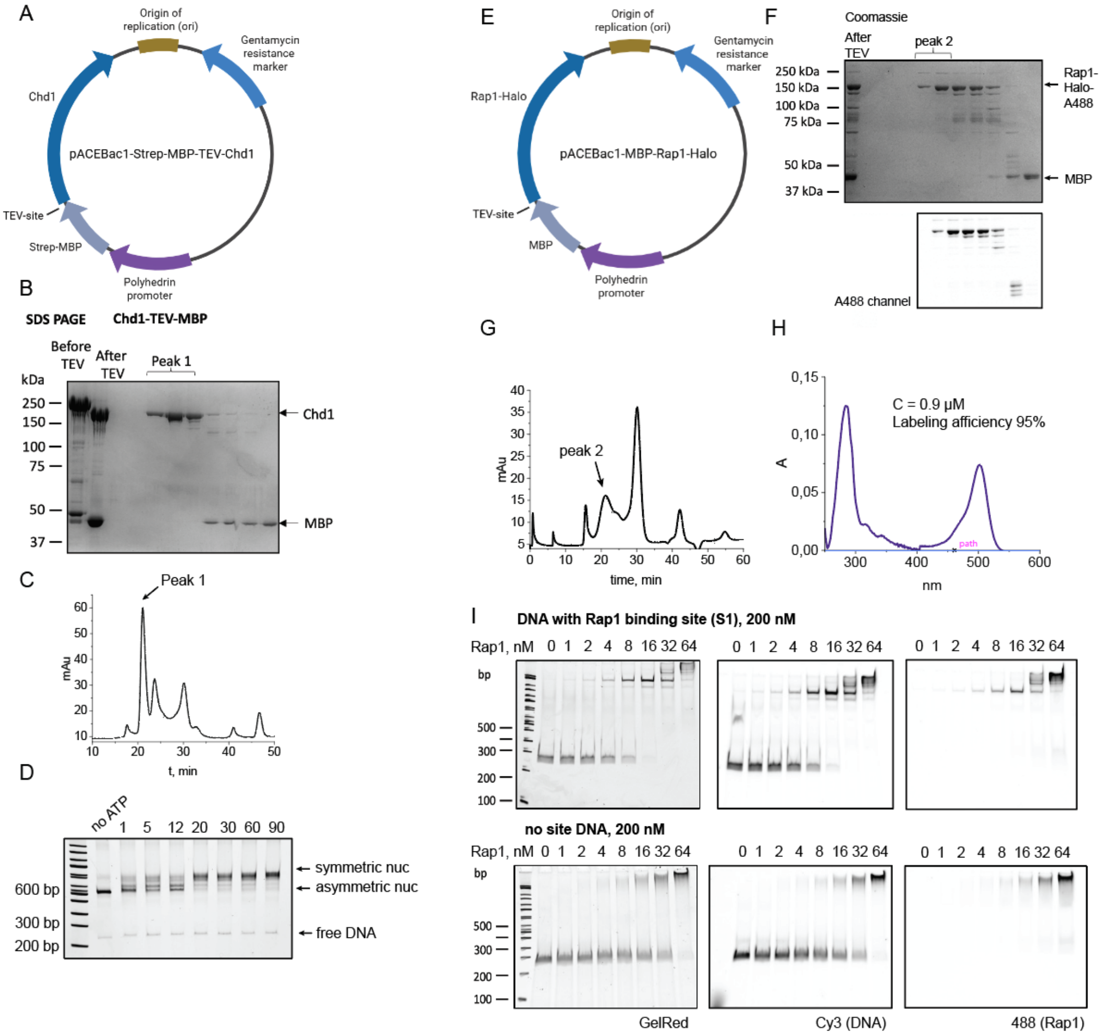



**Supplementary Figure 2. Purification of Rap1 and Chd1, reconstitution of nucleosomes.** **A**) Map of the pACEBac1-Strep-MBP-TEV-Chd1 construct. **B**) Coomassie-stained SDS-PAGE of the Chd1 purification: before and after TEV cleavage, and fractions across peak 1 from G). **C**) Size-exclusion chromatogram (S200) of TEV-cleaved Chd1; peak 1 was pooled. **D**) Chd1 remodeling assay. End-positioned nucleosomes were incubated with Chd1 and ATP for the indicated times Native PAGE, GelRed imaging. **E**) Map of the pACEBac1-MBP-Rap1-Halo expression construct used for insect cell expression. **F**) SDS-PAGE of the Rap1 purification, Coomassie-stained (top) and imaged in the Alexa Fluor 488 channel (bottom). **G**) Size-exclusion chromatogram (S200) of TEV-cleaved Rap1-Halo-A488; peak 2 contains labeled Rap1. **H**) UV-Vis spectrum of pooled Rap1-Halo-A488, giving a concentration of 0.9 µM and a HaloTag labeling efficiency of 95%. **I**) EMSA of Rap1 binding to 200 nM 250-bp DNA containing the RPL30 Rap1 site S1 (top) or a control DNA lacking a Rap1 site (bottom), titrated with 0–64 nM Rap1-Halo-A488. Gels imaged with GelRed (left), Cy3 (DNA, middle) and 488 nM (Rap1, right).

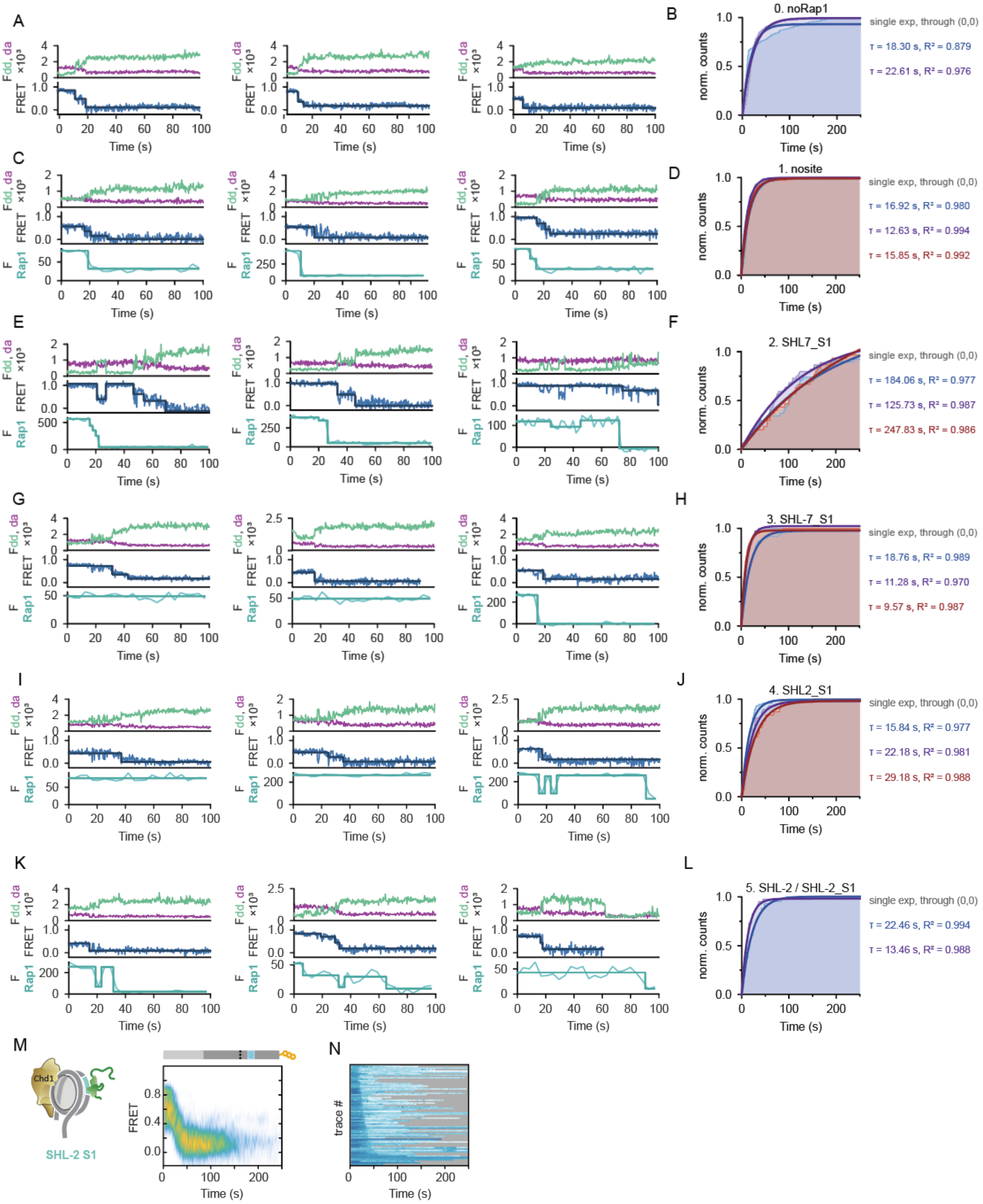


**Supplementary Figure 3. Chd1 remodeling of Rap1 bound nucleosomes.** (**A, C, E, G, I, K**) Representative smFRET traces in the absence of Rap1 (**A**) and in the presence of Rap1 for the no-site control (**C**), SHL7 S1 (**E**), SHL-7 S1 (**G**), SHL2 S1 (**I**) and SHL-2 S1 (**K**) nucleosomes. For each trace: donor and acceptor emission after donor excitation (Fdd, green; Fda, magenta), the calculated FRET efficiency (dark blue) with a step-fit overlaid, and, for C–K, Rap1-A488 fluorescence (cyan) with a step-fit overlaid, reporting Rap1 binding. **(B, D, F, H, J, L**) Cumulative distributions of survival times for the non-remodeled nucleosome population in the absence of Rap1 (**B**) and for the no-site control (**D**), SHL7 S1 (**F**), SHL-7 S1

(**H**), SHL2 S1 (J) and SHL-2 S1 (L) nucleosomes. Each panel shows three (**D, F, H, J**) or two (**B, L**) independent experiments fitted with a single exponential function constrained through the origin; time constants $\tau$ and $R^2$ are listed. (**M**) Schematic of the SHL-2 S1 nucleosome with Chd1 and Rap1 (left) and 2D FRET histogram for the remodeling reaction of SHL-2 S1 nucleosomes in the presence of Rap1 (right). (**N**) Rastergram of the data in (**M**) with each line representing the FRET efficiency of an individual nucleosome.

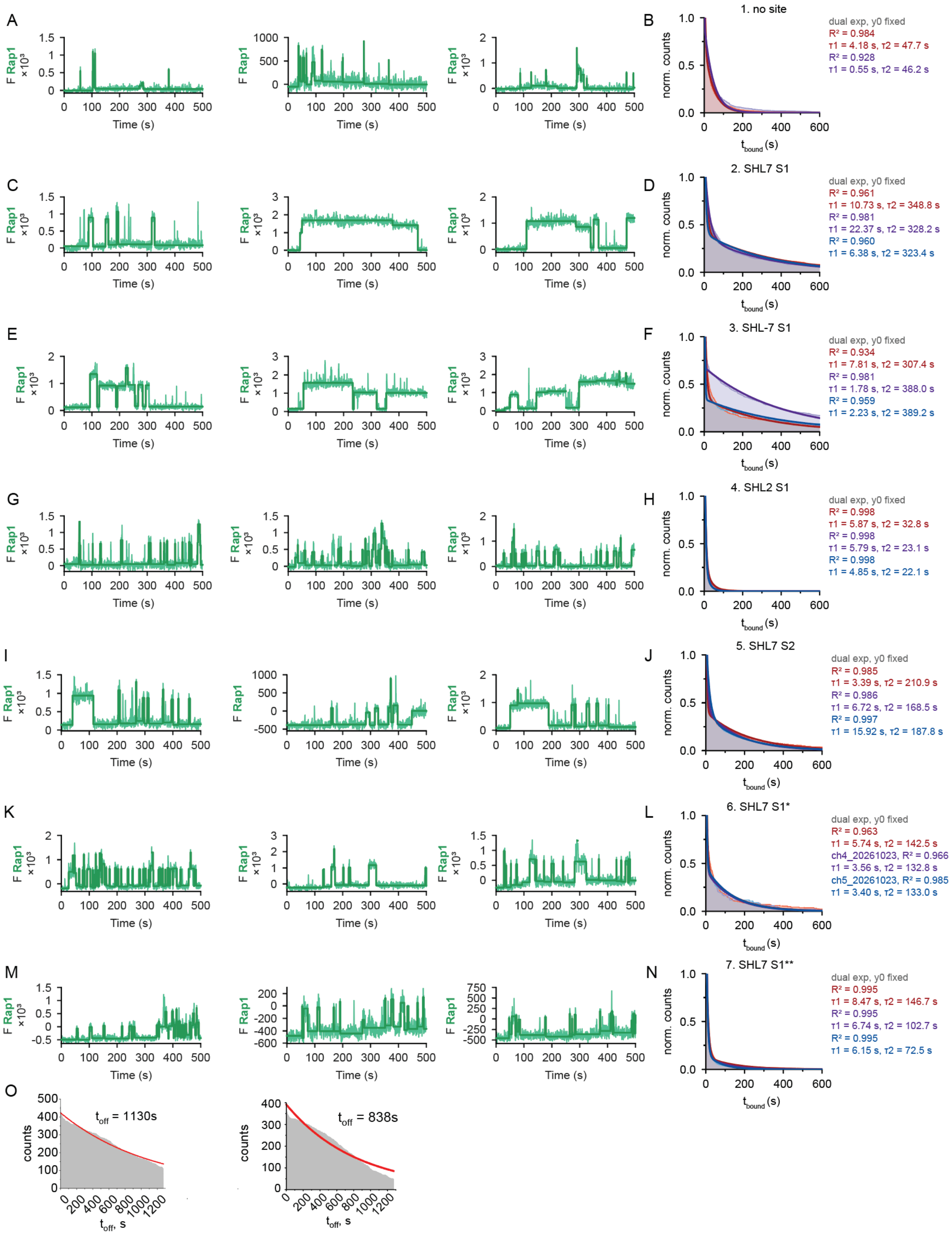


**Supplementary Figure 4. Rap1 binding kinetics on nucleosomes in the absence of Chd1. (A, C, E, G, I, K, M)** Representative single-molecule fluorescence traces of Rap1-Halo-JF549 binding to surface-immobilized nucleosomes, for the no-site control (**A**), SHL7 S1 (**C**), SHL-7 S1 (**E**), SHL2 S1 (**G**), SHL7 S2 (**I**), SHL7 S1* (**K**) and SHL7 S1** (**M**). Raw intensity (light green) is overlaid with the step-fit (dark green). No ATP or Chd1 present. Three traces are shown per construct. **(B, D, F, H, J, L, N)** Cumulative distributions of Rap1 dwell times for the corresponding constructs. Each panel shows independent experiments fitted with a double exponential with y0 fixed; $\tau_1$, $\tau_2$ and $R^2$ are given at right. **(O)** Photobleaching of JF549 under the same imaging conditions, measured on immobilized Rap1-Halo-JF549. Histograms with single-exponential fits (red).

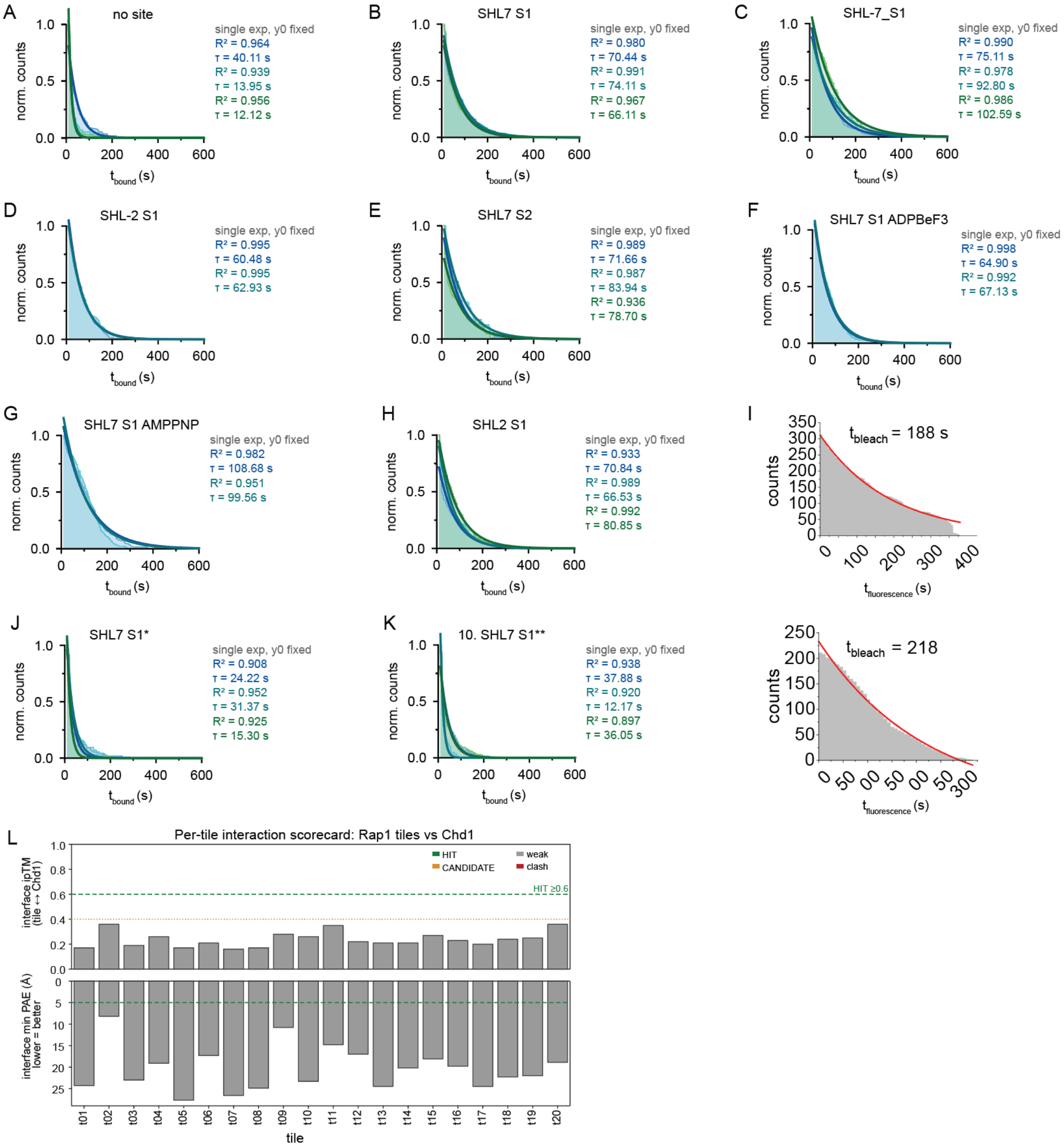


**Supplementary Figure 5. Rap1 binding kinetics in the presence of Chd1, and AlphaFold3 tiling screen for a Rap1–Chd1 interface. (A–H, J, K)** Cumulative distributions of Rap1-Halo-A488 dwell times on nucleosomes in the presence of Chd1, for: no-site control (**A**), SHL7 S1 (**B**), SHL-7 S1 (**C**), SHL-2 S1 (**D**), SHL7_S2 (**E**), SHL7 S1 with $ADP·BeF_3$ (**F**), SHL7 S1 with AMP-PNP (**G**), SHL2 S1 (**H**), SHL7 S1* (**J**) and SHL7 S1** (**K**). Each panel shows independent experiments fitted with a single exponential with y0 fixed; $\tau$ and $R^2$ are listed at right. **(I)** Photobleaching of Alexa Fluor 488-labeled Rap1 under the imaging conditions used here. Histograms fitted with single-exponential fits (red). **(L)** AlphaFold3 tiling screen for a direct Rap1–Chd1 interaction. Rap1 was divided into 20 overlapping tiles (t01–t20) and each was predicted in complex with full-length Chd1. Top: interface ipTM; dashed lines mark the HIT (≥0.6) and CANDIDATE (≥0.4) thresholds. Bottom: minimum interface PAE, with the 5 Å threshold indicated. No tile reached either threshold, arguing against a stable direct Rap1–Chd1 interface.

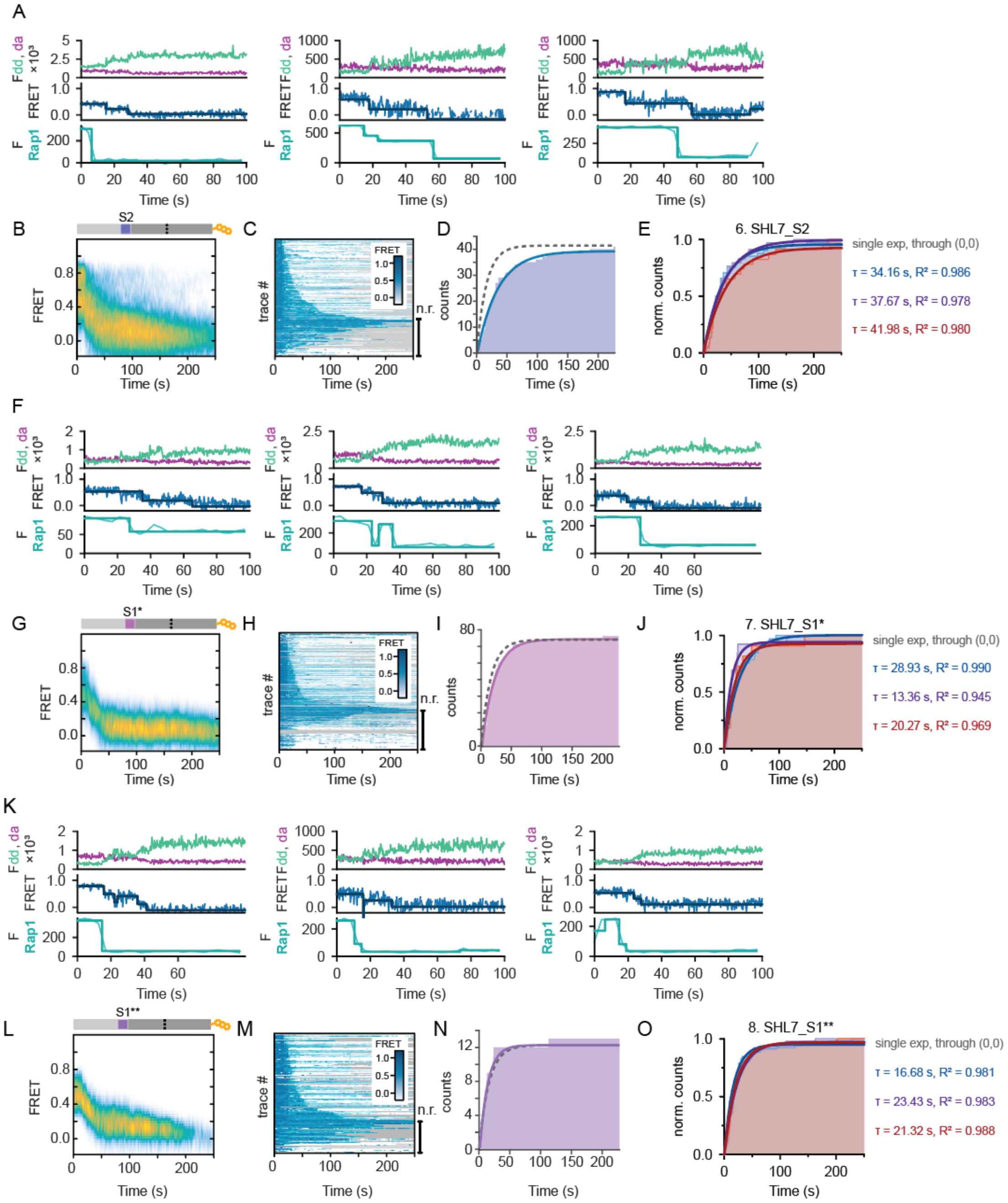


**Supplementary Figure 6. Chd1 remodeling of nucleosomes carrying the S2, S1* and S1** Rap1 sites in the presence of Rap1. (A, F, K)** Representative single-molecule traces upon Chd1 injection for SHL7_S2 (**A**), SHL7_S1* (**F**) and SHL7_S1** (**K**) nucleosomes in the presence of 1 nM Rap1. **(B, G, L)** 2D histograms of FRET efficiency upon Chd1 injection for nucleosomes carrying the S2 (**B**), S1* (**G**) and S1** (**L**) Rap1 site, in the presence of 1 nM Rap1. Data accumulated from n = 3 independent experiments. **(C, H, M)** Rastergrams of the data in B, G and L, each line representing the FRET efficiency of an individual nucleosome. Non-responding traces (n.r.) are marked at the right. **(D, I, N)** Cumulative histograms of survival times for S2 (**D**), S1* (**I**) and S1** (**N**) nucleosomes in the presence of Rap1. Data from an individual experimental repeat; **(E, J, O)** Normalized cumulative distributions of survival times for SHL7_S2 (**E**), SHL7_S1* (**J**) and SHL7_S1** (**O**), from three independent experiments fitted with a single exponential constrained through the origin. $\tau$ and $R^2$ are listed at right.

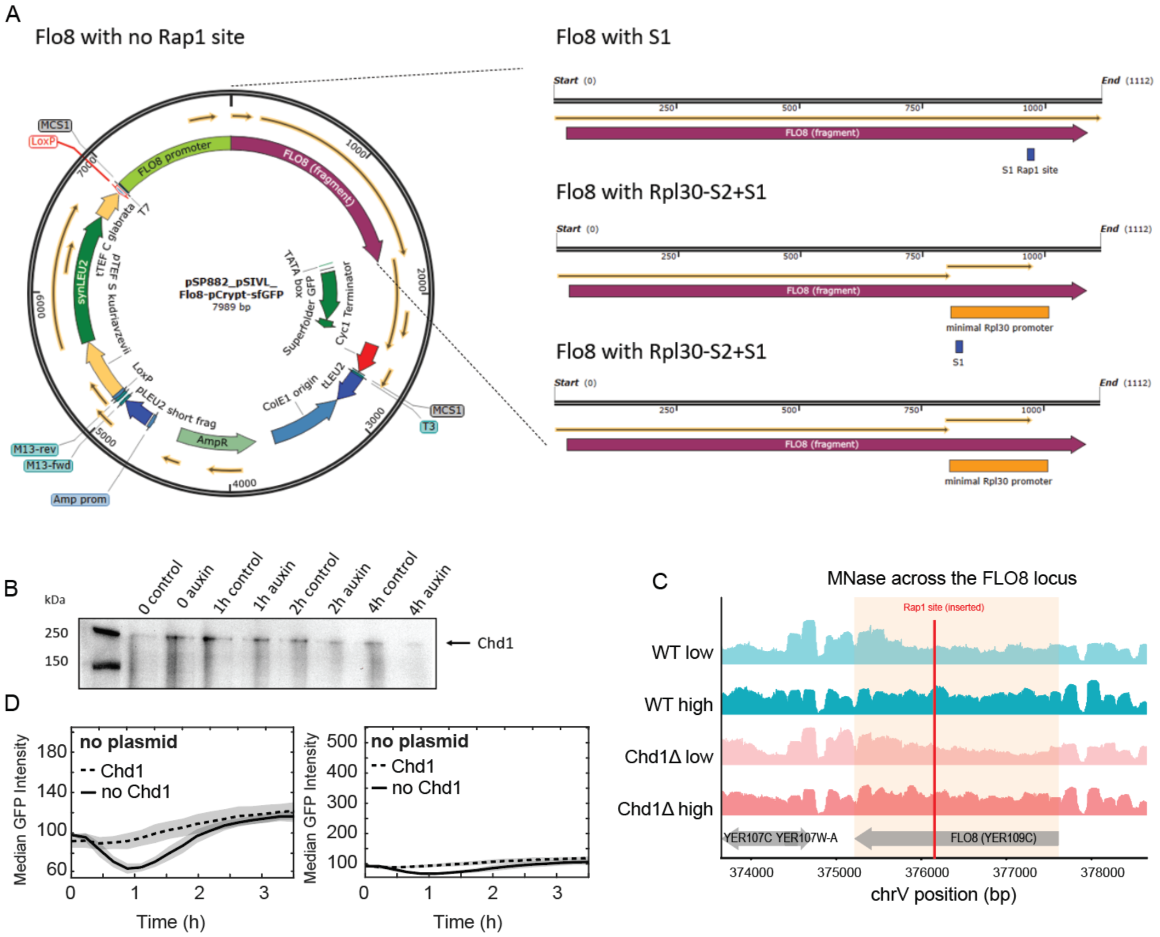


**Supplementary Figure 7. Reporter constructs, chromatin context, and Chd1-AID degradation controls for the yeast reporter assay. A**) Left: map of the pSP882_pSIVL Flo8-pCrypt-sfGFP reporter plasmid lacking a Rap1 site. Right: schematic of the FLO8 fragment in the three reporter variants — with the S1 Rap1 site alone, and with the minimal RPL30 promoter carrying S2+S1 inserted. For Sequences see **Supplementary Table 4**. **B**) Auxin-induced degradation of Chd1-AID. Top: culture $OD_{600}$ over the time course for control and auxin-treated cells. Bottom: anti-[tag] western blot of whole-cell extracts at 0, 1, 2 and 4 h after auxin addition. **C**) MNase-seq coverage across the FLO8 locus (chrV) in wild-type and *chd1Δ* cells at low and high MNase digestion, from ref. [77]. The red line marks the position at which the Rap1 site was inserted in the reporter constructs in (A). **D**) Fluorescence emission from auxin-treated cells lacking the reporter plasmid, with (dashed) and without (solid) Chd1. Lines are means of n = 3 independent cultures; shading = SEM. No plasmid-independent change in signal is observed.

### Supplementary tables

#### Supplementary Table 1. DNA sequences

| | |
|---|---|
| SHL7S1 DNA | 5 10 15 20 25 30 35 40 45 50 55 60<br>GGATAGTGTTCCGAGCTCCCACTCTAGAGGATCTCGACAGTGAAAACGCACACTGTGCCA<br>AGTACTTACGCGGCTACATCTGTGCACCCCGGTGCCGAGGCCGCTCAATTGGTCGTAGAC<br>AGCTCTAGCACCGCTTAAACGCACGTACGCGCTGTCCCCCGCGTTTTAACCGCCAAGGGG<br>ATTACTCCCTAGTCTCCAGGCACGTGTCAGATACTGCAGAGATCT |
| SHL7S2 DNA | 5 10 15 20 25 30 35 40 45 50 55 60<br>GGATAGTGTTCCGAGCTCCCACTCTAGAGGATCTCGACAGTGAAAACGCACACTGTGCCA<br>AGTACTTACGCGGCACCATCCATACATTCCGGTGCCGAGGCCGCTCAATTGGTCGTAGAC<br>AGCTCTAGCACCGCTTAAACGCACGTACGCGCTGTCCCCCGCGTTTTAACCGCCAAGGGG<br>ATTACTCCCTAGTCTCCAGGCACGTGTCAGATACTGCAGAGATCT |
| SHL7S1*DNA | 5 10 15 20 25 30 35 40 45 50 55 60<br>GGATAGTGTTCCGAGCTCCCACTCTAGAGGATCTCGACAGTGAAAACGCACACTGTGCCA<br>AGTACTTACGCGGCTACATCTCCGGTGCCGAGGCCGCTCAATTGGTCGTAGACAGCTCTA<br>GCACCGCTTAAACGCACGTACGCGCTGTCCCCCGCGTTTTAACCGCCAAGGGGATTACTC<br>CCTAGTCTCCAGGCACGTGTCAGATACTGCAGAGATCT |
| SHL7S1** DNA | 5 10 15 20 25 30 35 40 45 50 55 60<br>GGATAGTGTTCCGAGCTCCCACTCTAGAGGATCTCGACAGTGAAAACGCACACTGTGCCA<br>AGTACTTACGCGGCTACATATGTGCACCCCGGTGCCGAGGCCGCTCAATTGGTCGTAGAC<br>AGCTCTAGCACCGCTTAAACGCACGTACGCGCTGTCCCCCGCGTTTTAACCGCCAAGGGG<br>ATTACTCCCTAGTCTCCAGGCACGTGTCAGATACTGCAGAGATCT |
| SHL2S1 DNA | 5 10 15 20 25 30 35 40 45 50 55 60<br>GGATAGTGTTCCGAGCTCCCACTCTAGAGGATCTCGACAGTGAAAACGCACACTGTGCCA<br>AGTACTTACGCGGCTACACTGGAGAATCCCGGTGCCGAGGCCGCTCAATTGGTCGTAGAC<br>AGCTTACATCTGTGCACCACGCACGTACGCGCTGTCCCCCGCGTTTTAACCGCCAAGGGG<br>ATTACTCCCTAGTCTCCAGGCACGTGTCAGATACTGCAGAGATCT |
| SHL-7S1 DNA | 5 10 15 20 25 30 35 40 45 50 55 60<br>GGATAGTGTTCCGAGCTCCCACTCTAGAGGATCTCGACAGTGAAAACGCACACTGTGCCA<br>AGTACTTACGCGGCTACACTGGAGAATCCCGGTGCCGAGGCCGCTCAATTGGTCGTAGAC<br>AGCTCTAGCACCGCTTAAACGCACGTACGCGCTGTCCCCCGCGTTTTAACCGCCAAGGGG<br>ATTACTCCCTAGTCTCCAGGCACGTGTTACATCTGTGCACCATCT |
| nosite DNA | 5 10 15 20 25 30 35 40 45 50 55 60<br>GGATAGTGTTCCGAGCTCCCACTCTAGAGGATCTCGACAGTGAAAACGCACACTGTGCCA<br>AGTACTTACGCGGCTACACTGGAGAATCCCGGTGCCGAGGCCGCTCAATTGGTCGTAGAC<br>AGCTCTAGCACCGCTTAAACGCACGTACGCGCTGTCCCCCGCGTTTTAACCGCCAAGGGG<br>ATTACTCCCTAGTCTCCAGGCACGTGTCAGATACTGCAGAGATCT |

#### Supplementary Table 2. Survival times of non-remodeled nucleosomes with Rap1.

| Construct | n | traces | $\tau$(Chd1) [s] | $\tau$(Rap1) [s] | Rel. remodeling delay |
| --- | --- | --- | --- | --- | --- |
| no site | 3 | 160 | 15.17 ± 2.38 | 15.13 ± 2.25 | 1.02 ± 0.23 |
| SHL7 S1 | 3 | 266 | 19.73 ± 2.48 | 185.33 ± 61.01 | 9.27 ± 2.16 |
| SHL-7 S1 | 3 | 183 | 18.80 ± 0.07 | 10.08 ± 1.20 | 0.57 ± 0.07 |
| SHL2 S1 | 3 | 278 | 17.7 ± 6.93 | 22.40 ± 6.67 | 1.3 ± 0.28 |
| SHL-2 S1 | 3 | 163 | 18.9* | 17.96 ± 6.36 | 0.95 ± 0.34 |
| SHL7 S2 | 3 | 182 | 13.80 ± 0.95 | 37.94 ± 3.92 | 2.75 ± 0.24 |
| SHL7 S1* | 3 | 122 | 17.53 ± 2.48 | 20.87 ± 7.77 | 1.17 ± 0.30 |
| SHL7 S1** | 3 | 357 | 17.40 ± 2.27 | 20.47 ± 3.43 | 1.17 ± 0.05 |

Fit parameters for remodeling delay in the presence of Rap1. n: independent experiments. traces: total number of kinetic traces analyzed. *: only one repeat used to normalize data.

#### Supplementary Table 3. Rap1 binding times without Chd1.

| Construct | n | traces | $\tau_1$ (s) | A1 red | $\tau_2$ (s) | A2 red | $\tau_{1,\text{corr}}$ (s) | $\tau_{2,\text{corr}}$ (s) |
| --- | --- | --- | --- | --- | --- | --- | --- | --- |
| no site | 2 | 593 | 2.4 ± 2.6 | 0.79 ± 0.21 | 47.0 ± 1.1 | 0.21 ± 0.21 | 2.4 ± 2.6 | 49.2 ± 1.2 |
| SHL7 S1 | 3 | 1937 | 13.2 ± 8.3 | 0.76 ± 0.05 | 333 ± 14 | 0.24 ± 0.05 | 13.4 ± 8.5 | 493 ± 30 |
| SHL-7 S1 | 3 | 1834 | 3.9 ± 3.4 | 0.85 ± 0.07 | 362 ± 47 | 0.15 ± 0.07 | 4.0 ± 3.4 | 562 ± 107 |
| SHL2 S1 | 3 | 1014 | 5.5 ± 0.6 | 0.875 ± 0.013 | 26.0 ± 5.9 | 0.125 ± 0.013 | 5.5 ± 0.6 | 26.7 ± 6.2 |
| SHL7 S2 | 3 | 2606 | 8.7 ± 6.5 | 0.79 ± 0.08 | 189 ± 21 | 0.21 ± 0.08 | 8.8 ± 6.6 | 232 ± 32 |
| SHL7 S1* | 3 | 787 | 4.2 ± 1.3 | 0.83 ± 0.03 | 136 ± 6 | 0.17 ± 0.03 | 4.3 ± 1.3 | 157 ± 7 |
| SHL7 S1** | 3 | 1948 | 7.1 ± 1.2 | 0.928 ± 0.005 | 107 ± 37 | 0.072 ± 0.005 | 7.2 ± 1.2 | 121 ± 47 |

Rap1 binding times without Chd1. n: independent experiments. $\tau_{1,\text{corr}}$, $\tau_{2,\text{corr}}$: bleaching corrected residence times (for bleaching curves, see **Supplemental Figure 4**). $\tau_{2,\text{corr}}$ corresponds to $\tau_{\text{off,s}}$.

#### Supplementary Table 4. Rap1 binding with Chd1

| Sample | n | traces | A | $\tau$ (s) | $\tau_{corr}$ (s) |
| --- | --- | --- | --- | --- | --- |
| nosite | 3 | 363 | 235 ± 178 | 22.1 ± 15.7 | 26.0 ± 20.8 |
| SHL7 S1 | 3 | 466 | 176 ± 57 | 70.2 ± 4.0 | 147.1 ± 17.4 * |
| SHL-7 S1 | 3 | 537 | 198 ± 119 | 90.2 ± 13.9 | 166 ± 44 |
| SHL7 S1 ADP-BeFx | 2 | 563 | 476 ± 68 | 66.0 ± 1.6 | 97.9 ± 3.5 |
| SHL7 S1 AMPPNP | 2 | 552 | 353 ± 36 | 104.1 ± 6.5 | 215 ± 27 |
| SHL2 S1 | 3 | 556 | 189 ± 47 | 72.7 ± 7.3 | 114 ± 18 |
| SHL-2 S1 | 2 | 499 | 368 ± 18 | 61.7 ± 1.7 | 88.7 ± 3.6 |
| SHL7 S2 | 3 | 310 | 112 ± 52 | 78.1 ± 6.2 | 127 ± 16 |
| SHL7 S1* | 3 | 271 | 156 ± 16 | 23.6 ± 8.1 | 27.1 ± 10.3 |
| SHL7 S1** | 3 | 608 | 276 ± 41 | 28.7 ± 14.3 | 34.5 ± 18.7 |

Rap1 residence time in the presence of Chd1 ($\tau_{corr}$: corrected for photobleaching, see **Supplementary Figure 5**). * higher laser power was used, resulting in a bleaching time of 135 s.

### Supplementary Table 5. DNA sequences for cell experiments (only the important region)

| construct | DNA sequence |
| --- | --- |
| Flo8 reporter (no site) - region from Flo8 promoter - Flo8 coding sequence cryptic promoter with TATA box and TSS in uppercase - sfGFP | ttgcgaatcttgtatgtatgtgtcctgagggacctattgtatgcaatacttttttattgtattaaggttatgtga<br>gtttcgtcctgtaaagttgatcggcgcatctacacgccgccgatcaactcagcgatgattctcttggcatcgtcc<br>atctcgaaggaaagaacttaaagaaagctcaaaaagatgttgacgacgcaattcgaacagaaggcagctttcggc<br>gaatatcccagaacggaaataaccgggccttgcgtattttccatatgaatacgcgcaagttcaggtcatcttgta<br>cttgttctaatgaaagaatcacggcacgttactaattagcgggccccggatattggtcttgtacaaatgtaaatt<br>atttggcgatgtatagtacatgtaatttactgaaatatatgcaagttacctgcaggttttaccttctcctgcaca<br>ttcttgtgataagaatgtgaaaaatttttttgctgtatttccagttctaatgctggctctagtagtaacaaaaata<br>gaaaatgcctcgaataagtagccctgggagtgggatactgaggaattaaatgtttatgcaggcgtgtgcttgcgt<br>ccacatgcatgcatatcaatagtggacgcaacagggaccacagttcaactggccagggtccattgttgtgtttgc<br>caacgagtgtatagtgcatgaaatcgcgccttctcggcttcggactcttttacgagggtccggaagagcgtggga<br>agacaacgaagaaagaatggggtcacgatgaagttgtagagggttggtttgagaccggtactgataaaattcata<br>gaatacagattgaaaaagtgaccatttttttactcctgttcaagcgcatttgctttgataccattttgtttgccga<br>agacacggtgagttgacgttagtaagtcactgaggctataaaaaataaacacgaagacgtttatagacatatata<br>aagaggaaacgcattccgtggtagaatgagttataaagtgaatagttcgtatccagattcaattcctcccacgga<br>acaaccgtacatggcaagccagtataaacaagatttgcagagtaatattgcaatggcaacgaatagtgaacagca<br>gcgacaacaacagcagcagcagcaacagcagcaacagcagtagataaatcaacctacggcggaaaattcggattt<br>gaaggaaaaaatgaactgcaagaatgcgctcaatgagtacatatttgactttcttacgaagtcgtctttgaaaaa<br>cactgcagcagcctttgctcaagatgcgcacctagatagagacaaaggccaaaacccagtcgacggacccaaatc<br>taaagaaaacaatggtaaccagaatacgttctcgaaggtagtagatacacctcaaggctttttgtatgaatggtg<br>gcaaatattctgggacatctttaataccagttcttccagaggtggctcagagttcgctcagcaatattatcaact<br>agttcttcaagaacaaaggcaggaacaaatatatagaagcttggctgttcatgcggcaaggctacaacacgatgc<br>agaacgaagaggggaatatagtaacgaggacatagaacccatgcacttggctgctatgatgctaggaaatcctat<br>ggcacctgcggttcaaatgcgcaatgttaatatgaaccctataccaattcctatggttggtaaccctatcgttaa<br>taatttttccattccaccatacaataatgcaaaccccacgactggtgcaactgctgttgctcccacagcgccgcc<br>ttccggcgattttacgaatgtagggccaacccagaatcggagtcaaaacgttactggctggccagtctataatta<br>tccaatgcaacccactacggaaaatccagtgggaaacccgtgtaacaataataccacaaataatacaactaataa<br>caaatctccagtgaaccaacctaaaagtttaaaaactatgcattcaacagataaaccaaataatttcccgacgtc<br>aaaatctacaagaagtagatctgcaacctcaaaagcgaagggtaaagttaaagccggtctagtggctaagagacg<br>aagaaaaaataataccgctacagtttccgcgggatcgacgaacgcttgttcgccaaatattaccacaccaggctc<br>aacaacaagtgaacccgctatggtaggttcaagaataaataagactccaagatcagatattgctactaacttccg<br>caatcaagcaataatatttggcgaggaagatatttattctaattccaaatctagcccatcgttggatggagcatc<br>accttccgctttagcttctaaacagcccacaaaggtaaggaaaaatacaaaaaaggcatccacctcagcttttcc<br>agtagagtctacgagtaaactcggtggcaacagcgtggtgacaggtaaaaagcgcagtccccctaacactagagt<br>gtcgaggaggaaatccactccttctgttattctgaatgctgatgccactaaggatgagaataatatgttaagaac<br>attctcgaatactattgctccgaatattcattccgctccgcccactaaaactgcgaattctctaccttttccagg<br>TATAAAtttgggaagtttcaacaagccggctgtatccagtccattatcttcagtGACAGAgagttgcttcgatcc<br>agaaagtggcaagattgccggaaagaatgtccaagggtgaagagctatttactggggttgtacccattttggtag<br>aactggacggagatgtaaacggacataaattctctgttagaggtgagggcgaaggcgatgccaccaatggtaaat<br>tgactctgaagtttatatgcactacgggtaaattacctgttccttggccaaccctagtaacaactttgacatatg<br>gtgttcaatgtttctcaagatacccagaccatatgaaaaggcatgatttctttaaaagtgctatgccagaaggct<br>acgtgcaagagagaactatctcctttaaggatgacggtacgtataaaacacgagcagaagtgaaattcgaagggg<br>atacactagttaatcgcatcgaattaaagggtatagactttaaggaagatggtaatattctcggccataaacttg<br>agtataatttcaactcgcataatgtgtacattacagctgacaaacaaaagaacggaattaaagcgaattttaaaa<br>tcaggcacaacgtcgaagatgggtctgttcaacttgccgatcattatcagcaaaacacccctattggtgatggtc<br>cagtcttgttacccgataatcactacttaagcacacagtctagattgtcaaaagatccgaatgaaaagcgtgatc<br>acatggttttattggaatttgtcaccgctgcaggaataactcacggaatggacgagctttataagggatcctaaa |
| Flo8 reporter (S1 site) | ggctgttcatgcggcaaggctacaacacgatgcagaacgaagaggggaatatagtaacgaggacatagaacccat<br>gcacttggctgctatgatgctaggaaatcctatggcacctgcggttcaaatgcgcaatgttaatatgaaccctat<br>accaattcctatggttggtaaccctatcgttaataatttttccattccaccatacaataatgcaaaccccacgac<br>tggtgcaactgctgttgctcccacagcgccgccttccggcgattttacgaatgtagggccaacccagaatcggag<br>tcaaaacgttactggctggccagtctataattatccaatgcaacccactacggaaaatccagtgggaaacccgtg<br>taacaataataccacaaataatacaactaataacaaatctccagtgaaccaacctaaaagtttaaaaactatgca<br>ttcaacagataaaccaaataatttcccgacgtcaaaatctacaagaagtagatctgcaacctcaaaagcgaaggg<br>taaagttaaagccggtctagtggctaagagacgaagaaaaaataataccgctacagtttccgcgggatcgacgaa<br>cgcttgttcgccaaatattaccacaccaggctcaacaacaagtgaacccgctatggtaggttcaagaataaataa<br>gactccaagatcagatattgctactaacttccgcaatcaagcaataatatttggcgaggaagatatttattctaa<br>ttccaaatctagcccatcgttggatggagcatcaccttccgctttagcttctaaacagcccacaaaggtaaggaa<br>aaatacaaaaaaggcatccacctcagcttttccagtagagtctacgagtaaactcggtggcaacagcgtggtgac<br>aggtaaaaagcgcagtccccctaacactagagtgtcgggtgcacagatgtacccttctgttattctgaatgctga<br>tgccactaaggatgagaataatatgttaagaacattctcgaatactattgctccgaatattcattccgctccgcc<br>cactaaaactgc |

| | |
|---|---|
| Flo8 reporter with RPL30 promoter region (no site) - capital letters are from RPL30 region | ggctgttcatgcggcaaggctacaacacgatgcagaacgaagaggggaatatagtaacgaggacatagaacccat<br>gcacttggctgctatgatgctaggaaatcctatggcacctgcggttcaaatgcgcaatgttaatatgaaccctat<br>accaattcctatggttggtaaccctatcgttaataatttttccattccaccatacaataatgcaaaccccacgac<br>tggtgcaactgctgttgctcccacagcgccgccttccggcgattttacgaatgtagggccaacccagaatcggag<br>tcaaaacgttactggctggccagtctataattatccaatgcaacccactacggaaaatccagtgggaaacccgtg<br>taacaataataccacaaataatacaactaataacaaatctccagtgaaccaacctaaaagtttaaaaactatgca<br>ttcaacagataaaccaaataatttcccgacgtcaaaatctacaagaagtagatctgcaacctcaaaagcgaaggg<br>taaagttaaagccggtctagtggctaagagacgaagaaaaaataataccgctacagtttccgcgggatcgacgaa<br>cgcttgttcgccaaatattaccacaccaggctcaacaacaagtgaacccgctatggtaggttcaagaataaataa<br>gactccaagatcagatattgctactaacttccgcaatcaagcaataatatttggcgaggaagatatttattctaa<br>ttccaaatctagcccatcgttggatggagcatAAAAATATGTGTTTAGAAGCTAAAACGTTCCAAatttttcctt<br>aCCTAAGGTCTTTTTCCAAGAAACGTATCTTTTTTTCAGCTAGGGCCGCATTTAAATTTTTTTTTTTTTCAATTT<br>TTTTTCCTATTGGAGACGGAATGGCAAAGCTCACGCTGGGCGATAGCACGTAACCACGCTGGTGTATTTTCATCC<br>TAATCATaaggatgagaataatatgttaagaacattctcgaatactattgctccgaatattcattccgctccgcc<br>cactaaaactgc |
| Flo8 reporter with RPL30 promoter region (with S1) - capital letters are from RPL30 region | ggctgttcatgcggcaaggctacaacacgatgcagaacgaagaggggaatatagtaacgaggacatagaacccat<br>gcacttggctgctatgatgctaggaaatcctatggcacctgcggttcaaatgcgcaatgttaatatgaaccctat<br>accaattcctatggttggtaaccctatcgttaataatttttccattccaccatacaataatgcaaaccccacgac<br>tggtgcaactgctgttgctcccacagcgccgccttccggcgattttacgaatgtagggccaacccagaatcggag<br>tcaaaacgttactggctggccagtctataattatccaatgcaacccactacggaaaatccagtgggaaacccgtg<br>taacaataataccacaaataatacaactaataacaaatctccagtgaaccaacctaaaagtttaaaaactatgca<br>ttcaacagataaaccaaataatttcccgacgtcaaaatctacaagaagtagatctgcaacctcaaaagcgaaggg<br>taaagttaaagccggtctagtggctaagagacgaagaaaaaataataccgctacagtttccgcgggatcgacgaa<br>cgcttgttcgccaaatattaccacaccaggctcaacaacaagtgaacccgctatggtaggttcaagaataaataa<br>gactccaagatcagatattgctactaacttccgcaatcaagcaataatatttggcgaggaagatatttattctaa<br>ttccaaatctagcccatcgttggatggagcatAAAAATATGTGGTGCACAGATGTAACGTTCCAAatttttcctt<br>aCCTAAGGTCTTTTTCCAAGAAACGTATCTTTTTTTCAGCTAGGGCCGCATTTAAATTTTTTTTTTTTTCAATTT<br>TTTTTCCTATTGGAGACGGAATGGCAAAGCTCACGCTGGGCGATAGCACGTAACCACGCTGGTGTATTTTCATCC<br>TAATCATaaggatgagaataatatgttaagaacattctcgaatactattgctccgaatattcattccgctccgcc<br>cactaaaactgc |

#### Supplementary Table 6. List of plasmids

| Plasmid ID | Backbone | Insert |
|---|---|---|
| pSP882 | pSIV-Leu | pFLO8-FLO8 sfGFP |
| pSP883 | pSIV-Leu | pFLO8-FLO8 (S1 site) sfGFP |
| pSP884 | pSIV-Leu | pFLO8-FLO8 (pRPL30-S1 site) sfGFP |
| pSP885 | pSIV-Leu | pFLO8-FLO8 (pRPL30) sfGFP |

#### Supplementary Table 7. List of yeast strains used in this study

| Strain ID | Genotype | Information |
|---|---|---|
| ySP1525 | MATa<br>TIR-9Myc:URA3<br>CHD1-AID-Flag::hph<br>BAR1::NAT | Strain SC1377 generous gift from Daeyoup Lee, ref. [101] |
| ySP122 | W303 MATα | |
| ySP1535 | W303 MATα<br>TIR-9Myc:URA3<br>CHD1-AID-Flag::hph | Spore isolated from the cross between ySP122 and ySP1525 |
| ySP1558<br>ySP1559 | W303 MATα<br>TIR-9Myc:URA3<br>CHD1-AID-Flag::hph<br>pFLO8-FLO8-sfGFP:LEU2 | ySP1535 transformed with pSP882 |
| ySP1560<br>ySP1561 | W303 MATα<br>TIR-9Myc:URA3<br>CHD1-AID-Flag::hph<br>pFLO8-FLO8-(S1 site)-sfGFP:LEU2 | ySP1535 transformed with pSP883 |

| | | |
| --- | --- | --- |
| ySP1562<br>ySP1563 | W303 MATα<br>TIR-9Myc:URA3<br>CHD1-AID-Flag::hph<br>pFLO8-FLO8-(pRPL30-S1 site)-sfGFP:LEU2 | ySP1535 transformed with pSP884 |
| ySP1564<br>ySP1565 | W303 MATα<br>TIR-9Myc:URA3<br>CHD1-AID-Flag::hph<br>pFLO8-FLO8-(pRPL30)-sfGFP:LEU2 | ySP1535 transformed with pSP885 |
